# Obesity Alters the Immune Response to Estrogen Receptor Blockade and Enhances Sensitivity to PD-1 Immunotherapy in Metastatic Breast Cancer

**DOI:** 10.64898/2026.11.30.770040

**Authors:** Mason McGuire, Yue Xiong, Abbey E. Williams, Keely Adrian, Lisa M. Arendt

**Affiliations:** Program in Cellular and Molecular Biology, University of Wisconsin-Madison, 500 Lincoln Drive, Madison WI 53706; Department of Comparative Biosciences, School of Veterinary Medicine, University of Wisconsin-Madison, 2015 Linden Drive, Madison WI 53706; Program in Comparative Biomedical Sciences, University of Wisconsin-Madison, 1656 Linden Drive, Madison WI 53706

## Abstract

Obesity promotes breast cancer progression, metastasis, and resistance to therapy through systemic and local immune dysregulation that impairs effective anti-tumor immunity. Although endocrine therapies are primarily used to target estrogen receptor (ER)-positive tumor cells, estrogen signaling also regulates the function of multiple immune cell populations. We investigated whether obesity alters the immunologic effects of the selective estrogen receptor degrader (SERD) fulvestrant and enhances responsiveness to PD-1 checkpoint blockade. Diet-induced obese and lean mice were implanted with either ERα+ or ERα- mammary tumor cells and treated with vehicle, fulvestrant, anti-PD-1 antibodies, or combination therapy. Tumor growth, pulmonary metastasis, immune cell gene expression, and immune cell populations were evaluated in primary tumors and metastatic lungs. Fulvestrant alone did not reduce primary tumor growth or metastatic burden in either ERα+ or ERα- tumor model. However, obesity significantly altered immune cell transcriptional programs, promoting a common fulvestrant-responsive immune signature enriched for T-cell-associated pathways in both ERα+ and ERα- tumors. Within metastatic lungs, fulvestrant increased PD-1+CD8+ T cells and PD-L1-expressing CD115+ myeloid cells, indicating substantial remodeling of the immune microenvironment despite limited anti-tumor efficacy as a single agent. Combined fulvestrant and PD-1 blockade significantly reduced tumor growth and pulmonary metastasis, with the greatest therapeutic benefit observed in obese mice. Combination therapy was associated with reduced expression of immunosuppressive myeloid-associated genes, including *Cd163*, *Arg1*, and *Cd84* in the primary tumor immune cell population, as well as decreased abundance of PD-L1+CD115+ cells within metastatic lungs. Together, these findings demonstrate that obesity promotes a fulvestrant-responsive immune state that enhances responsiveness to PD-1 blockade independent of tumor ERα expression. These results identify obesity-associated immune remodeling as a therapeutic vulnerability and provide a rationale for combining endocrine therapy with immune checkpoint inhibition to improve outcomes in obesity-associated breast cancer.

## Introduction

More than 45% of women are classified as overweight or obese, representing a major public health challenge [1]. Independent of menopausal status, obesity is associated with more aggressive breast cancer phenotypes, including larger tumors, higher histologic grade, and increased metastatic potential across molecular subtypes [2, 3]. Patients with obesity at the time of breast cancer diagnosis experience a 40-46% greater risk of developing distant metastases [3, 4], particularly to the liver and lungs [5]. Further, obesity is associated with diminished responses to systemic treatment modalities, including chemotherapy and endocrine therapy [6, 7] and a 30-40% increase in breast cancer specific mortality [8]. Although obesity consistently promotes breast cancer progression, the mechanisms responsible for these poor outcomes remain incompletely understood.

Obesity promotes breast cancer progression and metastasis through effects on both systemic and local immune function. Adipose tissue in chronic obesity is characterized by persistent low-grade inflammation, increased recruitment and activation of macrophages, expansion of immunosuppressive myeloid populations, and elevated production of pro-inflammatory cytokines [9, 10]. Within the breast tumor microenvironment, these inflammatory changes reshape immune cell recruitment, composition, and functional activity, including altered infiltration and function, suppression of cytotoxic T-cell activity, and enrichment of regulatory immune populations that collectively impair anti-tumor immunity [11–13]. Emerging single-cell and transcriptional profiling studies further demonstrate that obesity reshapes immune-cell populations and signaling networks within breast tumors, resulting in distinct inflammatory and immunosuppressive states that support tumor progression [14]. The immune landscape of metastatic lesions also differs from the primary tumor site, with metastases exhibiting reduced lymphocytic infiltration and increased macrophage abundance, features that may promote metastasis [15, 16]. Because ERα+ and ERα− breast cancers exhibit fundamentally different immune landscapes [17–19], obesity-induced immune remodeling may differentially influence disease progression and therapeutic response across breast cancer subtypes. A better understanding of how obesity alters anti-tumor immunity may facilitate the development of more effective therapies for patients with breast cancer.

In addition to its well-established roles in mammary epithelial cell proliferation and survival, estrogen signaling is an important regulator of immune function. Estrogen receptors are expressed in multiple immune cell populations, including T cells, macrophages, and other myeloid cells, where they influence cytokine production, immune cell differentiation, and inflammatory responses [20–22]. Consequently, disrupting estrogen signaling may alter anti-tumor immunity through mechanisms that extend beyond direct effects on tumor cells. Fulvestrant, a selective estrogen receptor degrader (SERD), is widely used for the treatment of ERα+ breast cancer and has been shown to modulate immune and inflammatory signaling pathways within the tumor microenvironment [23]. Emerging evidence suggests that endocrine therapy can influence immune cell recruitment, activation, and responsiveness to immunotherapy, raising the possibility that therapeutic targeting of estrogen signaling may affect both lymphoid and myeloid compartments [24, 25]. However, whether obesity modifies the effects of fulvestrant on the tumor immune microenvironment and metastatic niche remains poorly understood.

Immune checkpoint inhibitors have improved outcomes for select patients with breast cancer; however, clinical benefit remains limited [26]. Although immunotherapy has shown the highest efficacy in immune-rich tumors such as triple-negative breast cancer, accumulating evidence suggests that endocrine therapies may influence anti-tumor immune responses and alter sensitivity to immune checkpoint blockade [27–29]. Obesity increases complexity by simultaneously promoting chronic inflammation and immune suppression, creating conditions that may either enhance or impede responses to immunotherapy depending on the cellular context [30]. While obesity has been shown to accelerate tumor growth and metastasis in both ERα+ and ERα− mammary tumors, it remains unclear whether obesity modifies the immune effects of endocrine therapy or influences interactions between estrogen signaling and immune checkpoint pathways. Additionally, the extent to which these effects depend on tumor ERα expression has not been defined. The objective of this study was to determine how obesity influences the effects of fulvestrant on the primary tumor and metastatic immune microenvironments in ERα+ and ERα− mammary tumors and to evaluate whether endocrine therapy can enhance responsiveness to PD-1 blockade during obesity.

## Methods

### Mouse Models

All animal procedures were approved by the University of Wisconsin Institutional Animal Care and Use Committee, according to guidelines published by the National Institutes of Health Guide for the Care and Use of Laboratory Animals (Animal protocol number V005188). All mice were housed in facilities accredited by the Association for Assessment and Accreditation of Laboratory Animal Care. Three-week-old-female FVB/N mice (Taconic; FVB/NTac) were fed either a standard chow low-fat diet (LFD, 16% kcal from fat; 2920X; Teklad Global; ENVIGO), or a high-fat diet (HFD, 60% kcal from fat; Test Diet 58Y1; 0056833) for sixteen weeks to induce obesity. Mice had access to food and water ad libitum and were weighed weekly.

### Tumor Cell Lines

Met-1 cells [31] were provided by Dr. Alexander Borowsky and were transduced with lentivirus encoding green fluorescent protein (GFP) as described [13]. TC2 GFP+ cells were provided by Dr. Linda Schuler [32]. Met-1 tumor cells were cultured in DMEM (Corning; 10-017-CV) supplemented with 10% FBS and TC2 cells were cultured in DMEM supplemented with 10% FBS and 1 mg/mL G418 (ThermoFisher Scientific, 11811023). All media contained 1% antibiotic/antimycotic solution, and cells were maintained at 37 °C in 5% CO2. Tumor cell lines were not further validated and were tested for mycoplasma prior to use in experiments (Idexx BioAnalytics, Columbia, MO, USA).

### Tumor Cell Transplantations

To generate tumors, 5 × 10^5^ Met-1 were suspended in 2:1 Matrigel:DMEM (Corning) or 5 × 10^4^ TC2 cells were suspended in PBS and injected bilaterally into the inguinal mammary glands of LFD- or HFD-fed FVB/N female mice. Tumor diameters were measured two times each week using calipers. Tumor volume was calculated using the formula (2*l/w^2^) [33]. Once tumors grew to 7mm in diameter, mice were injected subcutaneously with 25mg/kg fulvestrant (Medchem Express, Cat. No. HY-13636) from a stock solution of 100 mg/mL fulvestrant dissolved in DMSO or vehicle (DMSO) every 7 days based on previous studies [27, 34]. Anti-PD-1 (BioXCell, BE0146, clone RMP1-14) or rat IgG2a isotype control (BioXCell, 8E0089) antibodies were injected intraperitoneally at a concentration of 250 μg/0.2 mL in sterile PBS every 3 days. Injections were repeated until tumors grew to the humane endpoint of 15mm in diameter. Mice were then euthanized with CO2 asphyxiation.

### Tissue Collection

Metastatic lungs, mammary tumors, and uteruses were collected. Uterine weights were taken to confirm systemic distribution of fulvestrant. The three largest lobes of the lungs from each mouse were manually minced in 1mL of DMEM/F12 media supplemented with 10% FBS (Gibco, A52567-01), 1% antibiotic-antimycotic solution (Corning, 30-004-CI), 10 μg/mL insulin (Sigma-Aldrich, I0516), 5 ng/mL human epidermal growth factor (Sigma-Aldrich, E9644), and 0.5 μg/mL hydrocortisone (Sigma-Aldrich, H0888) and then digested for 45 mins at 37°C with 3 mg/mL collagenase A (Sigma-Aldrich, 11088793001),100 U/mL hyaluronidase (Sigma-Aldrich, H3506), and 0.1 mg/mL DNase I (Sigma-Aldrich, 8310104159001). The two smaller lobes of the lungs were fixed for 2 hours in 4% paraformalin at 4°C, followed by rinsing in PBS for 30 min 3 times. Lungs were incubated in 20% sucrose/PBS at 4°C overnight. The following day, the lungs were incubated in 30% sucrose/PBS for 1hr prior to snap-freezing in optimal cutting temperature compound (OCT, Fisher HealthCare Cat. No. 23-730-571) in a bath of methanol and dry ice. For collecting tumor tissue, one of the tumors was cut in half, with one section fixed in 10% formalin for 48 hr prior to paraffin embedding, and the other half was snap frozen in OCT. The second tumor was manually minced then digested for 75 min at 37°C with collagenase and DNase, in preparation for isolation of immune cells.

### Histology

Tissue was sectioned at the Experimental Pathology Laboratory (Carbone Cancer Center, University of Wisconsin-Madison). Frozen sections of lung tissue were incubated in cold methanol for 5 min and then rinsed with PBS before blocking in 5% BSA in TBST and incubating with primary antibodies (Table S1). Frozen sections of lung tissue and paraffin embedded tumor tissue underwent immunohistochemistry as described [35]. To quantify metastasis, lung tissue sections stained with GATA-3 antibodies were blinded then imaged using a Keyence BZ-X710 microscope. Lung tissue was tile-scanned in total and stitched using BZ-X Analyzer Software (v1.3.0.3). Metastasis was defined as 10 or more GATA-3+ cells in a cluster. Samples were blinded and two of five lung lobes were used to quantify metastasis by two investigators.

### Flow Cytometry

After digestion, lung and tumor samples were manually dissociated with a 20-gauge needle in 5% BCS/PBS. Samples were then incubated for 2 min in ACK lysis buffer (Quality Biological, 118-156-101) at room temperature to lyse erythrocytes. Next, samples were run through 100µm (Falcon, 352360) and 40µm (Falcon, 352340) cell strainers to isolate single cells. For each mouse, 500,000 lung cells were incubated with anti-CD16/32 antibody to block the Fc receptor (Table S1) at room temperature for 20 min. To assess viability, each lung sample was stained with Live/Dead Blue UV dye (ThermoFisher; L34961) in PBS for 30 min at 4°C in the dark. Cells heat-killed at 60°C for 5 min were included as a positive control. Samples were stained with CD45, CD3, CD4, CD8α, CD115, CD11b, PD-1, and PD-L1 antibodies to identify immune cell populations (Table S1). Samples were incubated with antibodies for 20 min in 2% BCS/PBS at 4°C. Cells were fixed with fixation buffer (Cytek, TNB-8222-L100) for 25 min at room temperature prior to cryopreservation in 90% FBS/10% DMSO as described [36]. Once all samples were collected, frozen samples were rapidly thawed at 37°C and resuspended in PBS. Flow cytometry was conducted on the same day for all samples on a Cytek Aurora Cytometer using SpectroFlo software. 50,000 events were read per sample. To assess overlap between fluorophore readouts, fluorescence minus one (FMO) controls and single color controls were made for each antibody from pooled lungs cells. In addition, single color controls were run on UltraComp ebeads (ThermoFisher, 01-2222-42), and a sample of unstained cells to determine fluorophore unmixing. Data was analyzed using FlowJo software (v10.1). Data from 3 separate experiments were combined and represented as a fold change of the percentage of each population normalized to the LFD-fed controls treated with vehicle or IgG.

### Gene Expression Analysis

Resected Met-1 or TC2 mammary tumors (n=3/group) were mechanically minced and digested to isolate single cells. CD45+ cells were isolated using Anti-Rat IgG Dynabeads (ThermoFisher Scientific, 11035) conjugated with CD45 antibodies (Biolegend, 103101; Table S1) per manufacturer instructions. Beads conjugated to CD45 antibodies were incubated with the tumor cell suspension for 30 minutes at 4°C. RNA was extracted using Qiagen RNA Microkit (Qiagen; 74004). Samples were tested for quality control by the Biotechnology Center (University of Wisconsin-Madison) using a NanoDrop One Spectrophotometer and Agilent 2100 Bioanalyzer. RNA with DV200 greater than 70% were sent to the Translational Research Initiatives in Pathology (TRIP) Laboratory (Carbone Cancer Center, University of Wisconsin-Madison) for analysis on the nCounter MAX System using the nCounter Bruker Immune Exhaustion Panel (Bruker Spatial Biology; XT-H-EXHAUST-12).

nCounter data was analyzed using ROSALIND software. Normalization, fold changes, and p-values were calculated using criteria provided by Bruker Spatial Biology. P-value adjustment was performed using the Benjamini-Hochberg method of estimating false discovery rates. Clustering of genes for the heat map of differentially expressed genes (DEG) was completed using the Partitioning Around Medoids (PAM) method. If samples failed quality control from either the UW-Madison Biotechnology Center or ROSALIND Analysis Software, the samples were excluded from the study. Up-regulated and down-regulated DEG were intersected by Venn analysis. DEG underwent STRING analysis (string-db.org, v12.0) to examine interactions among differentially expressed genes as well as to identify Gene Ontology (GO) annotations. Data from gene expression analysis is available in NCBI GEO under accession number GSE355640.

### Statistical Analysis

Results are reported as the mean ± standard error of the mean (SEM). Statistical differences with multiple groups with two or more treatments were determined using two-way analysis of variance (ANOVA) and Tukey’s multiple comparisons posttest. ROUT (Recommended Outlier Test) was used to determine whether uterus size corresponded to treatments. Individual letters denote groups that are significantly different from each other (p<0.05). All statistical analyses were performed with GraphPad Prism 9.4.1 (GraphPad Software).

## Results

### Fulvestrant Treatment Does Not Reduce Tumor Growth

To investigate the effect of endocrine therapy on the mammary tumor immune environment in obesity, we used two models of mammary tumor metastasis: TC2 cells, which model ERα+ tumors, and Met-1 cells, which lack ERα expression (Figure 1A) [37, 38]. Mice were randomized to receive either a low-fat diet (LFD) or high-fat diet (HFD) for 16 weeks, which we have previously shown to induce obesity [35]. Mice received mammary transplants of either ERα+ or ERα- mammary tumor cells lines. When tumors reached 7 mm in diameter, mice were treated with either vehicle or the selective estrogen receptor degrader (SERD), fulvestrant (Figure 1B). Mice fed HFD were significantly heavier than those fed the control diet three weeks after starting the diet (p<0.05, Figure 1C), as we have shown previously [35]. While HFD-fed mice were significantly heavier than LFD-fed mice (p=0.003), no differences in weight were observed in either group of mice following treatment with fulvestrant (Figure 1D).

**Figure 1.**
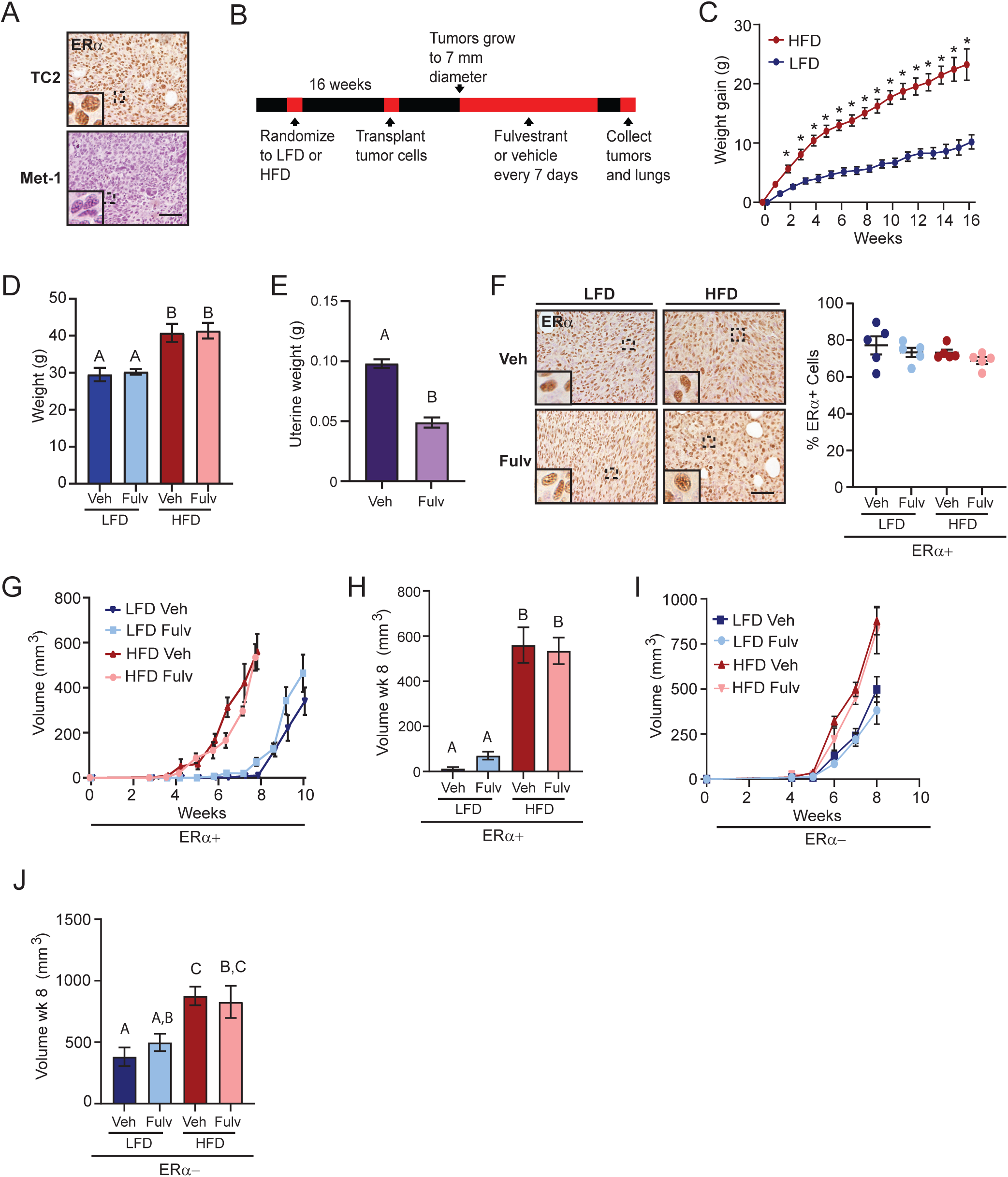
Obesity enhances tumor growth and is not abrogated by fulvestrant. (A) Schematic representation of syngeneic mouse model experiment testing effect of obesity and fulvestrant treatment on tumor growth and metastasis. (B) ERα expression in TC2 and Met1 cell lines. (C) Weight gain of HFD-fed and LFD-fed mice over sixteen weeks (n=10/group). Asterisks indicate statistical significance p<0.05). (D) Growth of ERα+ TC2 tumors (n=5/group). (E) Average tumor volume at week 8 after orthotopic implantation of TC2 cells. (F) Growth of ERα- Met1 tumors(n=5/group). (G) Average tumor volume at week 8 after orthotopic implantation of Met-1 cells. Groups that are significantly different from one another are represented by different letters (p<0.05). (H) Comparison of average uterine weights from mice treated with fulvestrant versus vehicle (n=10/group, Student’s t-test). (I) Representative images and percent of cells expressing ERα in TC2 tumor cells in mice treated with vehicle or fulvestrant. Magnification bar= 50 µm.

At the selected dose, fulvestrant showed systemic effects to decrease activity of ERα signaling, as demonstrated by significantly reduced uterine weights in mice treated with fulvestrant compared to mice treated with vehicle control (p<0.0001, Figure 1E). However, this dose of fulvestrant did not result in downregulation of ERα within TC2 tumor cells in treated LFD- or HFD-fed mice (Figure 1F), consistent with other studies [34]. No differences in ERα expression were observed in tumors from vehicle-treated LFD- or HFD-fed mice, showing that HFD did not alter ERα expression in TC2 tumors. As we observed previously [37], ERα+ tumor cells grew significantly faster in HFD-fed mice compared to LFD-fed mice (p<0.0001, Figure 1G, H). No significant differences in tumor growth were observed in either LFD- or HFD-fed mice treated with fulvestrant (Figure 1G, H), similar to results in this model following treatment in vivo with tamoxifen [38]. Similar to ERα+ tumors, ERα- Met-1 tumor cells also grew significantly faster in HFD-fed mice compared to LFD-fed mice (p=0.01, Figure 1I, J). No significant differences in tumor growth were observed in either group treated with fulvestrant compared to mice treated with vehicle (Figure 1I, J). Together, these results show that fulvestrant treatment does not have direct effects on tumor cell growth in these models

### Fulvestrant and Obesity Alter the Tumor Immune Environment

To understand the global effects of obesity and fulvestrant on immune cell function across ERα+ and ERα- tumors, we examined differentially expressed genes (DEGs) in isolated CD45+ tumor-infiltrating immune cells using the Bruker nCounter Immune Exhaustion Panel. Compared with tumor type-matched vehicle-treated controls, obesity induced distinct transcriptional responses in immune cells from ERα+ and ERα- tumors. In ERα+ tumors, HFD feeding resulted in 7 upregulated and 15 downregulated genes, while in ERα- tumors, 26 genes were upregulated and 26 genes were downregulated. Only two-obesity-associated transcriptional changes were shared in immune cells between the two tumor models: increased expression of *Csf-1* expression and decreased expression of *Grap2* (Fig. 2A, Table S2). These findings suggest that obesity differentially influences the tumor immune microenvironment according to tumor ERα status. These results potentially reflect differences in the composition or functional state of immune cell populations within the ERα+ and ERα- tumors, as has been reported in human breast tumors of differing ERα status [39].

**Figure 2.**
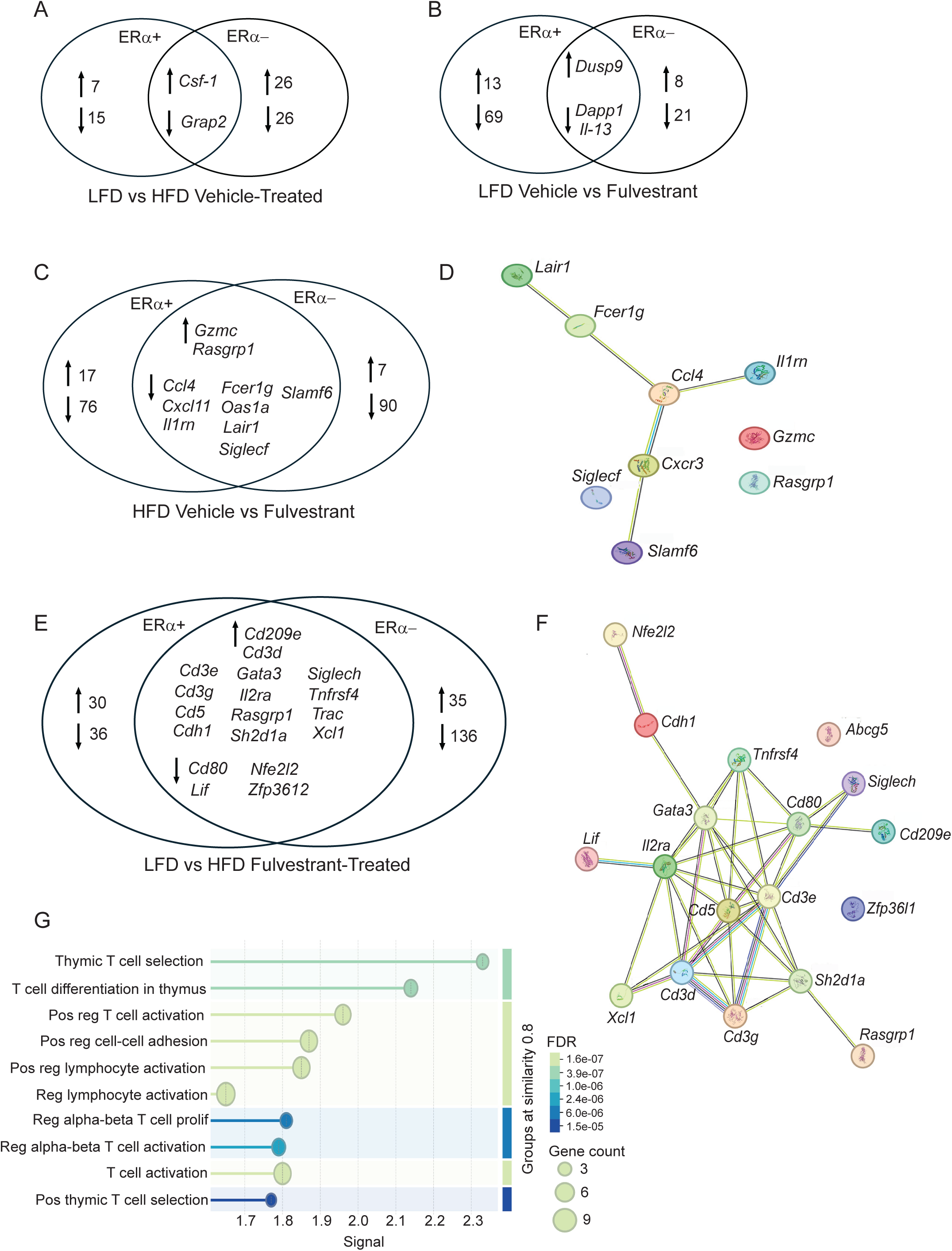
HFD and fulvestrant in combination reduce heterogeneity of immune cell gene expression in tumors. (A) Comparison of genes differentially regulated by obesity in immune cells isolated from ERα+ and ERα- tumors from LFD and HFD-fed fed mice. (B) Comparison of genes differentially regulated by fulvestrant in immune cells isolated from ERα+ and ERα- tumors from LFD-fed mice treated with vehicle or fulvestrant. (C) Comparison of genes differentially regulated by fulvestrant in immune cells isolated from ERα+ and ERα- tumors from HFD-fed mice treated with vehicle or fulvestrant. (D) String analysis of functional relationships among genes in immune cells that were differentially regulated by fulvestrant treatment in tumors of HFD-fed mice. (E) Comparison of genes differentially regulated by obesity in immune cells isolated from ERα+ and ERα- tumors from LFD or HFD-fed mice treated with fulvestrant. (F) String analysis of functional relationships among genes in immune cells differentially regulated by obesity in tumors of LFD and HFD-fed mice treated with fulvestrant. (G) GO ontology enrichment of genes in immune cells differentially regulated by obesity in tumors of LFD and HFD-fed mice treated with fulvestrant.

Fulvestrant has been reported to modulate the tumor microenvironment and influence immune pathways associated with anti-tumor responses (Chakraborty et al, Abrahamsson et al). Consistent with this, comparison of immune cells isolated from ERα+ and ERα- tumors of LFD-fed mice treated with vehicle or fulvestrant showed largely distinct transcriptional responses, with only three shared DEGs: upregulation of *Dusp9* and downregulation of *Dapp1* and *Il-13* (Fig. 2B, Table S3). However, fulvestrant treatment resulted in a greater number of shared DEGs in immune cells isolated from ERα+ and ERα− tumors in obese mice (Figure 2C, Table S4). Fulvestrant enhanced expression of *Gzmc* and *Rasgrp1*, while decreasing expression of eight additional transcripts. STRING analysis demonstrated that most of these genes were connected through a network centered on *Ccl4* (Figure 4D). These findings suggest that obesity promotes a common immune transcriptional response to fulvestrant that is less dependent on tumor ERα status.

Analysis of tumor-infiltrating immune cells comparing HFD-fed and LFD-fed mice treated with fulvestrant revealed the largest DEG overlap between ERα+ and ERα- tumors (Fig. 2E). STRING analysis demonstrated that these shared DEGs were functionally connected through a network centered on *Cd3* transcripts (Fig. 2F). Consistent with this finding, Gene Ontology analysis identified enrichment of pathways associated with positive regulation of T-cell activation and function (Fig. 2G). Together, these data suggest that obesity promotes a common fulvestrant-induced immune transcription program across ERα+ and ERα- tumors, characterized by enhanced expression of T-cell associated genes. These findings raise the possibility that obesity may potentiate the effects of fulvestrant on T-cell mediated immune responses independent of tumor ERα status.

### Fulvestrant and Obesity Alter Immune Cell Populations in Metastasis

To determine the effects of obesity and fulvestrant on metastatic burden, we quantified GATA3+ metastatic foci in the lungs of tumor-bearing mice. Consistent with our previous findings, HFD-fed mice exhibited a significantly greater number of lung metastasis than LFD-fed mice (Fig. 3A, B) [37]. However, fulvestrant treatment did not reduce the number of metastatic foci in mice bearing either ERα+ or ERα- tumors compared with their respective vehicle-treated controls (Fig. 3A, B). These findings indicate that despite inducing transcriptional changes in tumor-infiltrating immune cells, fulvestrant was insufficient to suppress obesity-associated metastatic progression in either tumor model.

**Figure 3.**
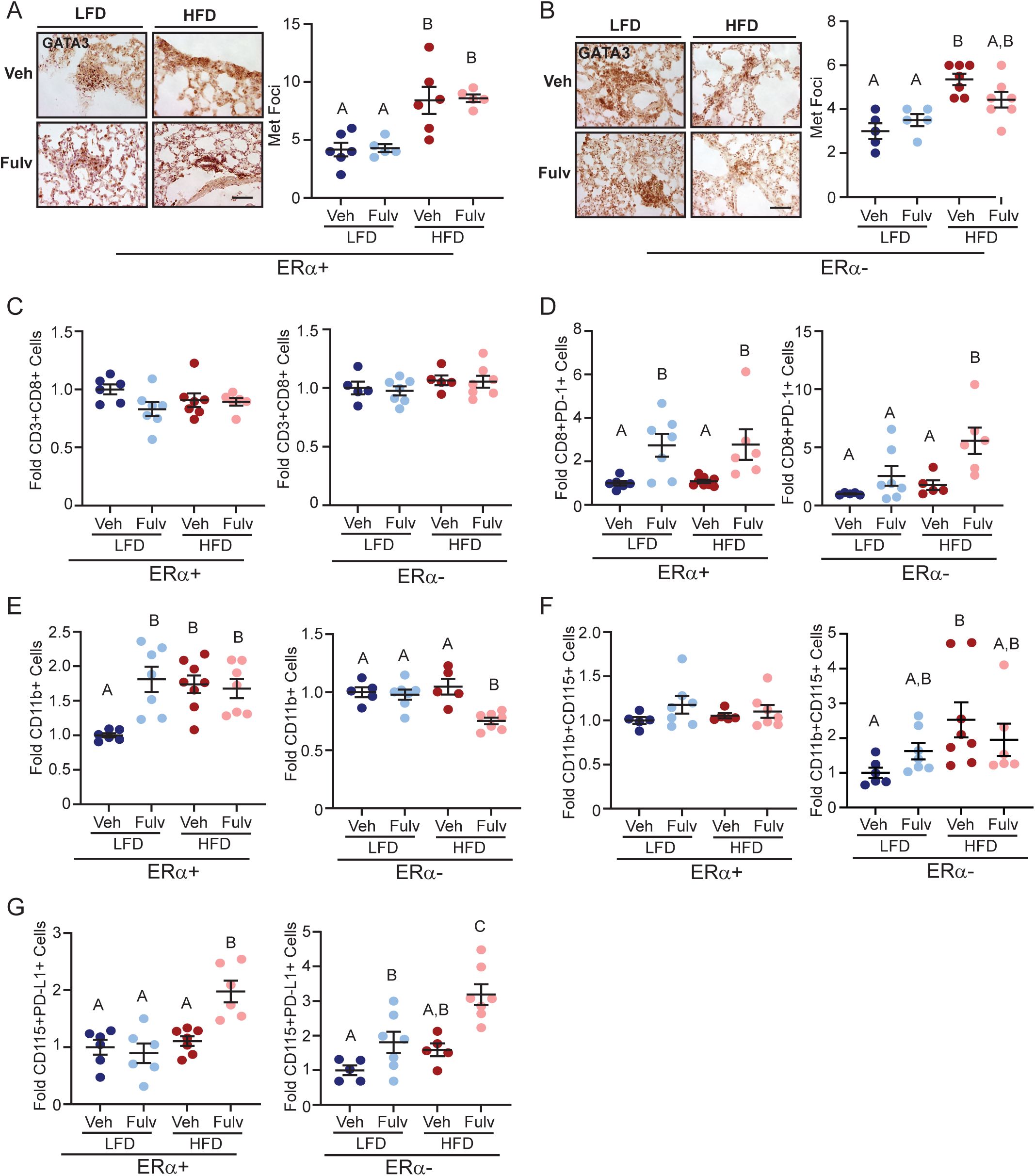
Fulvestrant induces PD-1 expression in T-cells and PD-L1 expression in macrophages in metastatic lungs of mice. Representative images and quantification of lung metastases from ERα+ (A) and ERα- (B) tumors from LFD and HFD-fed mice treated with vehicle or fulvestrant. Quantification of CD8+ T cells (C), CD8+ PD-1+T cells (D), CD11b+ myeloid lineage cells (E), CD11b+CD115+ macrophages (F), and CD115+PD-L1+ macrophages (G) in metastatic lungs by flow cytometry. Groups that are significantly different from one another are represented by different letters (Two-way ANOVA with Tukey’s Multiple Comparisons Test, p<0.05). Magnification bar= 50 µm.

We next examined the effect of fulvestrant and obesity on immune cell populations within the metastatic environment using flow cytometry (Fig. S1). No significant differences in the frequency of total CD45+ immune cells were identified in either ERα+ or ERα- models (Fig. S2A). Likewise, neither HFD feeding nor fulvestrant treatment significantly altered the percentage of CD8+ or CD4+ cells in either model (Fig. 3C, Fig. S2B). In contrast, fulvestrant treatment significantly increased the percentage of PD-1+CD8+ T-cells in both LFD-fed (p=0.04) and HFD-fed (p=0.03) mice bearing ERα+ metastasis (Fig. 3D). In the ERα- model, fulvestrant-induced increases in PD-1+CD8+ T cells were observed only in HFD-fed mice (p=0.01, Fig. 3D).

Within the myeloid compartment, distinct responses to obesity and fulvestrant were observed between the two metastatic models. In ERα+ metastatic lungs, the frequency of CD11b+ cells was significantly increased following fulvestrant treatment in LFD-fed mice (p=0.001) and was also elevated in HFD-fed mice compared to LFD-fed controls (p=0.008, Fig. 3E). No differences in CD11b+ cell abundance were observed between vehicle and fulvestrant-treated HFD-fed mice (Fig. 3E). In contrast, in ERα- metastatic lungs, HFD-fed mice treated with fulvestrant exhibited significantly reduced CD11b+ cells compared to all other groups (Fig. 3E).

No significant differences in the CD11b+CD115+ population were observed among treatment groups in ERα+ metastatic lungs (Fig. 3F). However, in the ERα- metastasis model, HFD feeding resulted in a significant increase in CD11b+CD115+ cells compared to LFD-fed mice (p=0.01, Fig. 3F). Although changes in the abundance of CD11b+CD115+ cells were modest, fulvestrant markedly altered their phenotype, as reflected by PD-L1 expression. In ERα+ metastatic lungs, fulvestrant signficantly increased the percentage of PD-L1+CD115+ cells in HFD-fed mice compared to all other groups (Fig. 3G). Similarly, in the ERα- model, fulvestrant increased PD-L1+CD115+ cells in LFD-fed mice relative to vehicle-treated controls (p=0.04, Fig. 3G), while HFD-fed mice treated with fulvestrant displayed the highest frequency of PD-L1+CD115+ cells among all groups (Fig. 3G). Together, these findings indicate that fulvestrant substantially alters the myeloid compartment within metastatic lungs, particularly by increasing PD-L1 expression on CD115+ myeloid cells. While several myeloid responses differed according to tumor ERα status, the induction of PD-L1+CD115+ cells was observed in both models and was most pronounced in obese mice.

### PD-1 Blocking Antibody and Fulvestrant Abrogates Tumor Growth in Obese Mice

To investigate whether fulvestrant could enhance the efficacy of immune checkpoint blockade, mice were randomized to receive HFD or LFD, transplanted with either ERα+ or ERα- tumor cells, then treated with vehicle and IgG control, anti-PD-1 antibodies alone, or anti-PD-1 antibodies in combination with fulvestrant (Fig. 4A). In the ERα+ model, no significant differences in tumor growth were observed among treatment groups in LFD-fed mice (Fig. 4B, C). However, anti-PD-1 and fulvestrant significantly reduced tumor growth in HFD-fed mice compared to controls (p=0.04, Fig. 4B, C). A similar pattern wase observed in the ERα- model. While neither treatment significantly affected tumor growth in the LFD-fed mice, the combination of anti-PD-1 and fulvestrant significantly suppressed tumor growth in HFD-fed mice relative to controls (Fig. 4D, E). These findings indicate that obesity enhances the antitumor efficacy of combined fulvestrant and PD-1 blockade and suggest that fulvestrant sensitizes tumors to immune checkpoint inhibition in an obesity-dependent manner, regardless of tumor ERα status.

**Figure 4.**
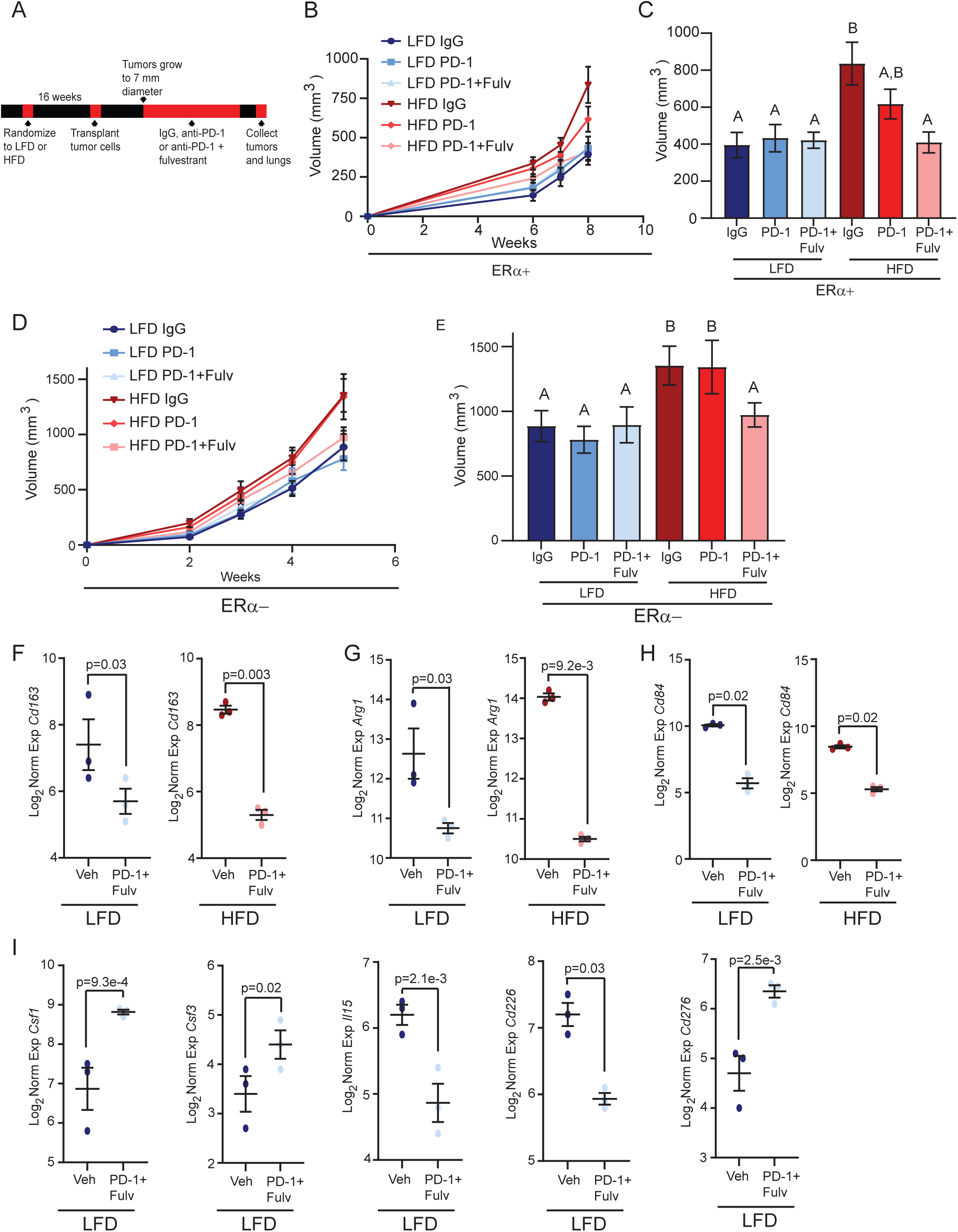
Anti-PD-1 antibodies in combination with fulvestrant reduce tumor growth in obese mice. (A) Schematic of drug dosing schedule. (B) Tumor growth curves of ERα+ tumors (n=5-6/group). (C) Average tumor volume at week 8 for ERα+ tumors (Two-way ANOVA with Tukey’s Multiple Comparisons Test). (D) Tumor growth curves of ERα- tumors (n=5-6/group). (E) Average tumor volume at week 5 for ERα- tumors (Two-way ANOVA with Tukey’s Multiple Comparisons Test). Log2 normalized gene expression of *Cd163* (F), *Arg1* (G), and *CD84* (H) from immune cells isolated from ERα+ tumors from LFD and HFD-fed mice. (I) Log2 normalized gene expression of *Csf1*, *Csf3*, *Il15*, *Cd226*, and *Cd276* from immune cells isolated from ERα+ tumors from LFD-fed mice. Groups that are significantly different from one another are represented by different letters (p<0.05).

To examine how combined PD-1 blockade and fulvestrant altered immune cell function within tumors, immune cells were isolated from the ERα+ tumors of control or combination therapy-treated mice. In LFD-fed mice, treatment with anti-PD-1 antibodies and fulvestrant induced numerous significant changes in immune cell gene expression (Fig. S3A, Table S6). In contrast, only 10 DEGs were identified in immune cells isolated from the tumors of HFD-fed mice receiving combination therapy (Fig. S3B, Table S6). Despite the difference in the number of DEGs, dual therapy significantly decreased expression of *Cd163*, *Arg1*, and *Cd84* in both LFD- and HFD-fed mice (Fig. 4F-H), genes commonly associated with immunosuppressive myeloid cell function. However, immune cells from LFD-fed mice also showed increased expression of genes encoding myeloid cell chemoattractants, *Csf1* and *Csf3*, and immune checkpoint receptor *Cd276*, and decreased expression of the immune stimulatory genes *Il15* and *Cd226* (Fig. 4I). Together, these findings suggest that combination therapy reduces immunosuppressive myeloid-associated gene expression in both dietary groups. However, immune cells from LFD-fed mice exhibit additional transcriptional changes that may counterbalance anti-tumor immune responses, whereas immune cells from HFD-fed mice display a more focused transcriptional program characterized primarily by reduced expression of immunosuppressive myeloid markers.

### Dual Therapy Creates Anti-Tumor Immune Environment in Metastatic Lungs

Strikingly, we found that combined treatment with fulvestrant and anti-PD-1 antibodies significantly reduced lung metastases in both ERα+ and ERα- tumor models. In the ERα+ model, dual therapy significantly decreased the number of lung metastasis in both LFD-fed and HFD-fed mice compared to their respective control groups (Fig. 5A, Fig S4A). In HFD-fed mice, treatment with anti-PD-1 antibodies alone also significantly reduced metastases compared to HFD-fed control mice (p=<0.0001, Fig. 5A). In the ERα- model, however, significant reductions in metastasis were observed only in mice receiving combined anti-PD-1 and fulvestrant treatment, regardless of diet (Fig. 5B, Fig. S4B). These findings demonstrate that fulvestrant enhances the anti-metastatic efficacy of PD-1 blockade in both ERα+ and ERα− tumors and suggest that this benefit is not dependent on tumor ERα expression.

**Fig 5.**
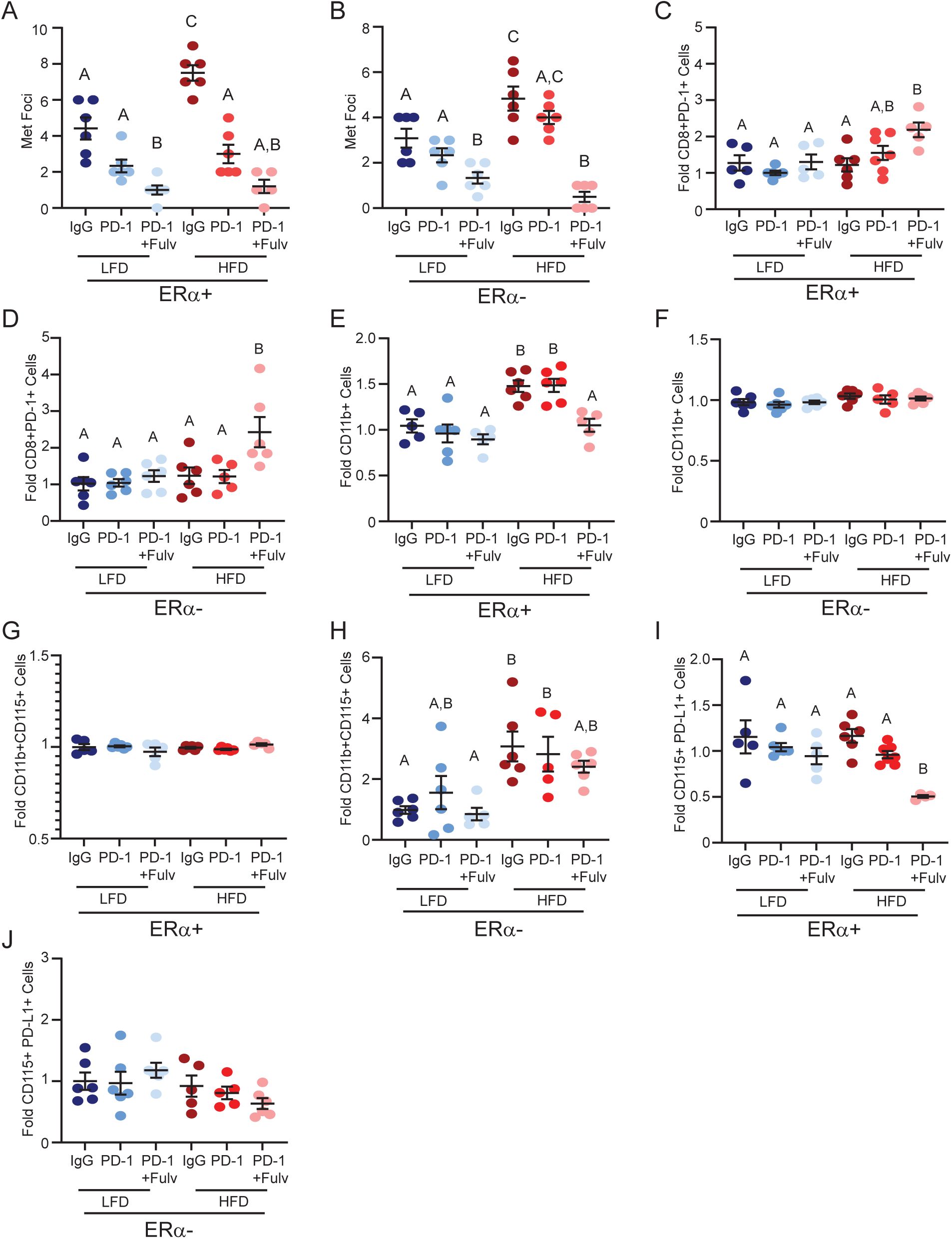
Combined fulvestrant and anti-PD-1 therapy promotes a favorable, anti-tumor immune environment in metastatic lungs of HFD-fed mice. Quantification of lung metastases by treatment group from ERα+ (A) and ERα- (B) tumors. Flow cytometry quantification of CD8+ PD-1+ T cells in lungs with ERα+ metastasis (C) or ERα- metastasis (D); CD11b+ myeloid lineage cells in lungs with ERα+ metastasis (E) or ERα- metastasis (F); CD11b+CD115+ macrophages in lungs with ERα+ metastasis (G) or ERα- metastasis (H); and CD115+PD-L1+ macrophages in lungs with ERα+ metastasis (I) or ERα- metastasis (J). Groups that are significantly different from one another are represented by different letters (Two-way ANOVA with Tukey’s Multiple Comparisons Test, p<0.05).

Although combined anti-PD-1 and fulvestrant treatment reduced metastatic burden in both LFD- and HFD-fed mice, therapy-associated changes in immune cell populations were observed predominantly in the lungs of HFD-fed mice. No significant differences were observed in the percentage of CD45+, CD4+ or CD8+ cells in either the ERα+ or ERα- models (Fig. S5A-C). However, in both models, the percentage of PD-1+CD8+ T cells was significantly increased only in HFD-fed mice treated with combination therapy compared to all other treatment groups (Fig. 5C, D).

Within the myeloid compartment, distinct responses were observed between the ERα+ and ERα- models. In the ERα+ model, HFD-fed mice had significantly increased CD11b+ cells compared to LFD-fed mice (p=0.003, Fig. 5E). Dual therapy reduced CD11b+ cells only in HFD-fed mice relative to control-treated mice (Fig. 5E). In contrast, no significant changes in CD11b+ cells were observed among treatment groups in the ERα- model (Fig. 5F).

Analysis of CD11b+CD115+ cells further highlighted model-specific differences. In the ERα+ model, no significant differences in the percentage of CD11b+CD115+ cells were observed in any of the treatment groups (Fig. 5G). In the ERα- model, HFD-fed mice had significantly elevated CD11b+CD115+ cells compared with LFD-fed mice (p=0.01, Fig. 5H), although combination therapy did not significantly alter this population (Fig. 5H). Despite the limited changes in cell abundance, differences in PD-L1 expression suggested functional alterations in myeloid cells. In the ERα+ model, HFD-fed mice treated with combination therapy had significantly reduced CD115+PD-L1+ cells compared with all the other treatment groups (Fig. 5I), consistent with a less immunosuppressive myeloid phenotype. However, no significant differences in CD115+PD-L1+ cells were observed among treatment groups in the ERα− model (Fig. 5J).

Together, these findings indicate that the immune effects of combined PD-1 blockade and fulvestrant are most evident in obese mice and are characterized by increased PD-1+CD8+ T cells in both tumor models. In ERα+ metastases, these changes are accompanied by reductions in CD11b+ cells and PD-L1-expressing CD115+ myeloid cells, suggesting a shift toward a less immunosuppressive metastatic microenvironment. Although the specific myeloid responses differed between ERα+ and ERα− tumors, the shared increase in PD-1+CD8+ T cells in obese mice is consistent with enhanced responsiveness to checkpoint blockade following combination therapy.

## Discussion

Here we demonstrate that fulvestrant enhances the antitumor and anti-metastatic efficacy of PD-1 blockade in obesity, despite having little effect as a single agent. While fulvestrant did not reduce primary tumor growth or metastatic burden in either ERα+ or ERα− mammary tumor models, combining fulvestrant with PD-1 blockade significantly reduced tumor size in obese mice. Lung metastasis was decreased only by the drug combination in both diets, with the greatest net effect in the obese mice. These therapeutic benefits were observed regardless of tumor ERα expression, suggesting that the activity of fulvestrant extends beyond direct tumor cell targeting. Mechanistically, fulvestrant induced substantial changes in tumor immune cell transcriptional programs and promoted alterations in T-cell and myeloid cell populations, particularly in obese hosts. Together, these findings identify obesity as a context in which endocrine therapy can enhance responsiveness to immune checkpoint blockade and support a previously underappreciated role for estrogen signaling in regulating antitumor immunity.

Obesity significantly altered immune cell transcriptional programs within the tumor microenvironment, although these effects differed substantially between ERα+ and ERα− tumors. Consistent with previous reports demonstrating distinct immune landscapes across breast cancer subtypes [17, 19], obesity induced largely non-overlapping changes in gene expression in tumor-infiltrating immune cells isolated from ERα+ and ERα− tumors. These results show that the impact of obesity on anti-tumor immunity is influenced by the underlying tumor context. Despite these baseline differences, obesity increased the similarity of immune responses to fulvestrant across both tumor models. In obese mice, fulvestrant regulated a greater number of shared immune-related genes in ERα+ and ERα− tumors, and these common transcriptional changes were enriched for pathways associated with T-cell activation and function. These findings suggest that obesity may establish a conserved inflammatory or immunoregulatory state that enhances the responsiveness of immune cells to estrogen receptor antagonism independent of tumor ERα expression. Given that estrogen receptors are expressed by multiple immune cell populations, including T cells, macrophages, and other myeloid cells [20, 40], it is likely that fulvestrant acts directly on immune cells within the tumor microenvironment rather than exclusively through effects on tumor cells. The emergence of a shared fulvestrant-responsive immune signature in both ERα+ and ERα− tumors suggests that estrogen-regulated immune pathways remain therapeutically targetable even in tumors lacking ERα expression, thereby extending the potential utility of endocrine therapy beyond direct inhibition of tumor cell signaling.

Although fulvestrant altered immune cell populations within metastatic lungs, these changes were insufficient to reduce tumor growth or metastatic burden in either ERα+ or ERα− tumor-bearing mice. Interestingly, fulvestrant increased the abundance of PD-1+CD8+ T cells within metastatic lesions, particularly in obese mice. While PD-1 expression can reflect recent T-cell activation, sustained PD-1 expression is also commonly associated with T-cell dysfunction and exhaustion [41], suggesting that fulvestrant may promote the accumulation of T cells with limited effector activity. In diverse ERα- tumor models, estrogen treatment enhanced immunosuppressive myeloid lineage cells, and inhibition of estrogen signaling promoted expansion of inflammatory macrophages [27, 42, 43]. We observed that fulvestrant increased the frequency of PD-L1-expressing CD115+ myeloid cells in both tumor models, particularly in obese mice. PD-L1 expression on myeloid cells has been linked to suppression of cytotoxic T-cell activity and promotion of immune evasion [44], raising the possibility that fulvestrant simultaneously induces both immune activation of CD8+ T cells and compensatory immunoregulatory mechanisms within the metastatic microenvironment [44, 45]. However, the functional significance of increased PD-L1 expression on macrophages in our models remains unclear, as PD-L1 expression on tumor-associated macrophages has also been associated with improved clinical outcomes in patients with breast cancer [46] and may predict responsiveness to immune checkpoint inhibitors [47, 48]. Many of these effects were observed in mice bearing ERα− tumors despite the absence of tumor cell ERα expression showing that fulvestrant influences immune cells independent of tumor cell-intrinsic estrogen signaling. These findings suggest that the immune effects of fulvestrant may arise, at least in part, through direct modulation of estrogen-responsive immune populations within the tumor microenvironment [20–22]. Although these immune alterations were insufficient to reduce tumor growth or metastatic burden as a single agent, they may establish a permissive immune state that can be effectively exploited by PD-1 blockade.

The ability of fulvestrant to enhance the efficacy of PD-1 blockade in the context of obesity represents one of the most significant findings of this study. These results suggest that endocrine therapy can reprogram obesity-associated immune dysfunction and uncover immune vulnerabilities that are effectively targeted by PD-1 inhibition. Mechanistically, combination therapy reduced the expression of the immunosuppressive myeloid-associated genes *Cd163*, *Arg1*, and *Cd84*, suggesting diminished myeloid-mediated immune suppression within the tumor microenvironment [49, 50]. In metastatic lungs, dual therapy was also associated with reduced abundance of CD11b+ cells and PD-L1-expressing CD115+ myeloid cells in ERα+ tumors, supporting a shift toward a less immunosuppressive metastatic niche [51, 52]. These findings are consistent with accumulating evidence that estrogen receptor signaling regulates anti-tumor immunity and that endocrine therapies can remodel the tumor immune microenvironment and influence responsiveness to immune checkpoint blockade [20–22]. The enhanced efficacy of combination therapy in obese mice is also notable given reports that obesity is associated with improved responses to immune checkpoint inhibitors in several cancer types [30], a phenomenon potentially attributed to obesity-induced alterations in T-cell function, leptin signaling, and the gut microbiome [53–55]. Together these data support a model in which obesity creates a unique immunologic context that renders tumors particularly susceptible to combined estrogen receptor antagonism and PD-1 blockade. More broadly, our findings provide evidence that endocrine therapies can augment immunotherapy responses through direct effects on the immune microenvironment, thereby extending the therapeutic relevance of estrogen receptor targeting beyond direct inhibition of tumor cell signaling.

Limitations of this study should be considered. Although the TC2 and Met-1 transplant models recapitulate many features of obesity-associated mammary tumor progression and metastasis, they may not fully capture the complexity and heterogeneity of human breast cancer. Consistent with previous reports, treatment with fulvestrant at 25 mg/kg did not significantly reduce ERα expression in TC2 tumors despite evidence of systemic estrogen receptor antagonism, as demonstrated by reduced uterine weights. These findings are consistent with studies showing that fulvestrant-induced ER degradation can be incomplete and that ER transcriptional repression is not necessarily correlated with the extent of receptor degradation, suggesting that receptor immobilization and inhibition of ER activity may be more important determinants of therapeutic response than ER loss alone [56, 57]. Although the immune alterations observed in ERα− tumors indicate that fulvestrant can act independently of tumor cell ERα expression, the relative contributions of tumor cell-intrinsic and immune cell-mediated estrogen receptor signaling to the therapeutic and immunologic responses remain unclear. Furthermore, transcriptional analyses were performed on bulk CD45+ immune cells and therefore could not identify the individual immune cell populations responsible for the observed changes in gene expression. Future studies using single-cell transcriptomic approaches and immune cell-specific estrogen receptor targeting strategies will be important for defining the cellular mechanisms through which obesity and endocrine therapy interact to regulate anti-tumor immunity. The observation that combined fulvestrant and PD-1 inhibition suppressed both primary tumor growth and metastatic progression in obese mice, regardless of tumor ERα status, suggests that estrogen-regulated immune pathways represent a therapeutic vulnerability in obesity-associated breast cancer.

The translational implications of these findings are particularly relevant given ongoing efforts to improve the efficacy of immunotherapy in breast cancer. Although immune checkpoint inhibitors have demonstrated clinical benefit in subsets of patients with breast cancer, responses remain variable and have generally been limited in hormone receptor-positive disease. Our findings suggest that modulation of estrogen signaling may represent a strategy to enhance anti-tumor immunity and improve responsiveness to PD-1 blockade, particularly in the setting of obesity. Importantly, the ability of fulvestrant to augment the anti-tumor effects of PD-1 inhibition in both ERα+ and ERα− tumors suggests that the immune consequences of estrogen receptor antagonism extend beyond direct effects on tumor cells. This concept is supported by ongoing clinical evaluation of endocrine therapy and immune checkpoint inhibitor combinations, including a phase II trial of pembrolizumab plus fulvestrant in patients with ER+/HER2− metastatic breast cancer and trials combining pembrolizumab with endocrine therapy and CDK4/6 inhibition in hormone receptor-positive disease [58, 59]. In addition, the phase III KEYNOTE-756 study demonstrated that the addition of pembrolizumab to neoadjuvant chemotherapy followed by adjuvant pembrolizumab and endocrine therapy significantly improved pathologic complete response rates in patients with high-risk ER+/HER2− breast cancer [60]. Collectively, these findings provide a preclinical rationale for combining endocrine therapy with immune checkpoint blockade and suggest that obesity-associated immune remodeling may identify patients particularly likely to benefit from this therapeutic approach.

## Ethics declaration

This study was conducted in accordance with the following guidelines for animal welfare: University of Wisconsin Institutional Animal Care and Use Committee (Protocol V005188).

## Acknowledgements

The authors would like to thank Xintong Wang for technical assistance. This research was supported by TEAM-Science R25GM083252 (AEW), R01CA227542 (LMA), and Howard Hughes Medical Institute through the James H. Gilliam Fellowships for Advanced Study Program GT14953 (AEW). The authors thank the University of Wisconsin Carbone Cancer Center Experimental Animal Pathology, Flow Cytometry, and Translational Research Initiative in Pathology (TRIP) Laboratories supported by P30 CA014520, for use of their facilities and services. Additional support was provided by the Flow Cytometry Laboratory NIH S10 OD025225-01 for Cytek Aurora Spectral Cytometer, and TRIP Laboratory Office of the Director NIH S10 OD023526 for its Bruker Spatial Biology nCounter services.

