## Supplementary Figure 1 for "Obesity Alters the Immune Response to Estrogen Receptor Blockade and Enhances Sensitivity to PD-1 Immunotherapy in Metastatic Breast Cancer"

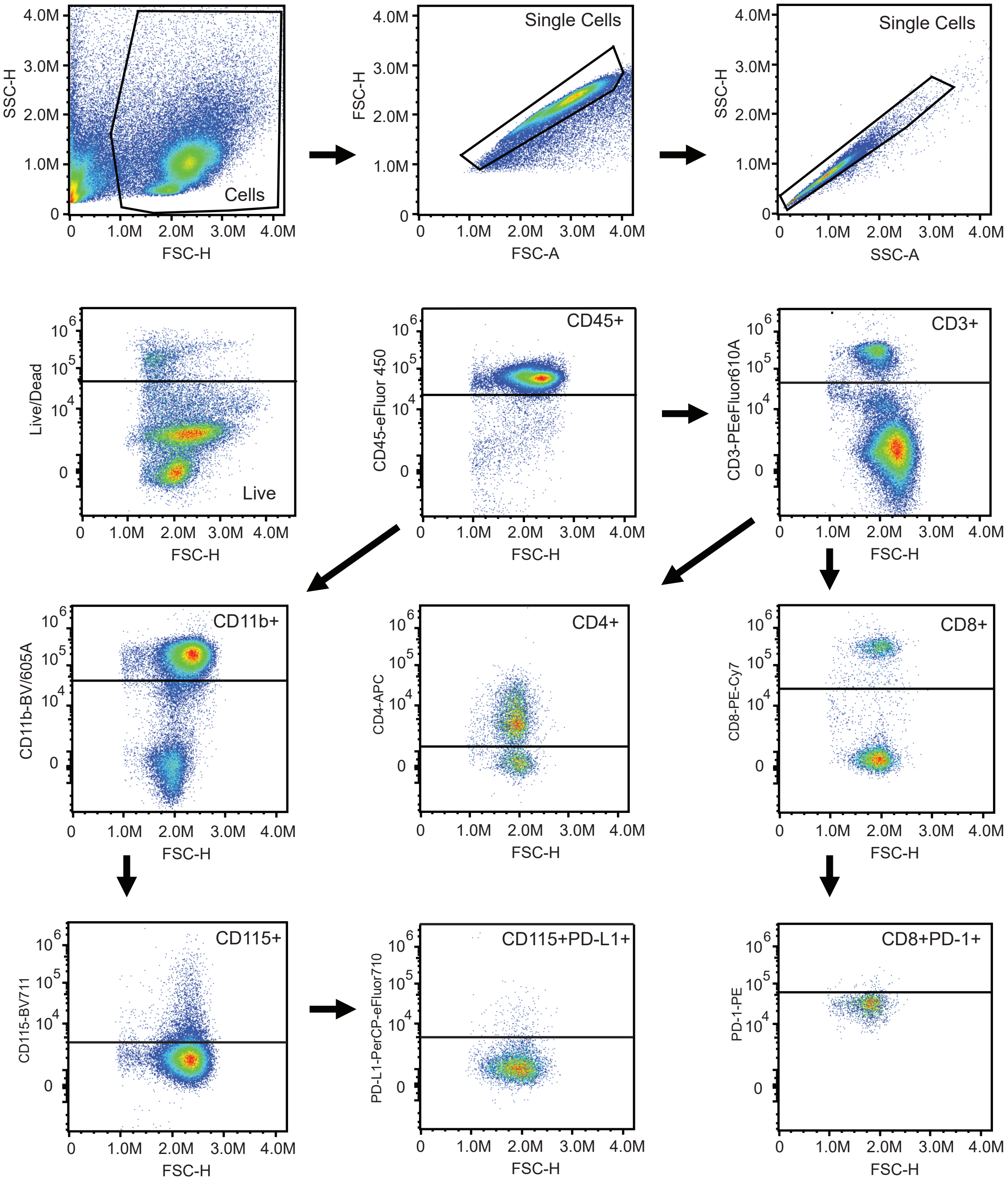


**Figure S1. Gating strategy for flow cytometry.** Events were gated to separate cells from debris, followed by gates to remove doublets based on forward and side scatter height and area. Cells were gated based on live/dead dye uptake. Immune cells were gated using CD45 expression followed by CD3 expression. CD3+ cells were gated for CD4+ T cells and CD8+ T cells. CD8+ T cells were gated for expression of PD-1. Myeloid cells were identified in the CD45+ cells by expression of CD11b. CD11b+ cells were gated for CD115, then CD115+ cells were gated for PD-L1. All gates were set based on fluorescence minus one controls.
