## Supplementary Figure 2 for "Obesity Alters the Immune Response to Estrogen Receptor Blockade and Enhances Sensitivity to PD-1 Immunotherapy in Metastatic Breast Cancer"

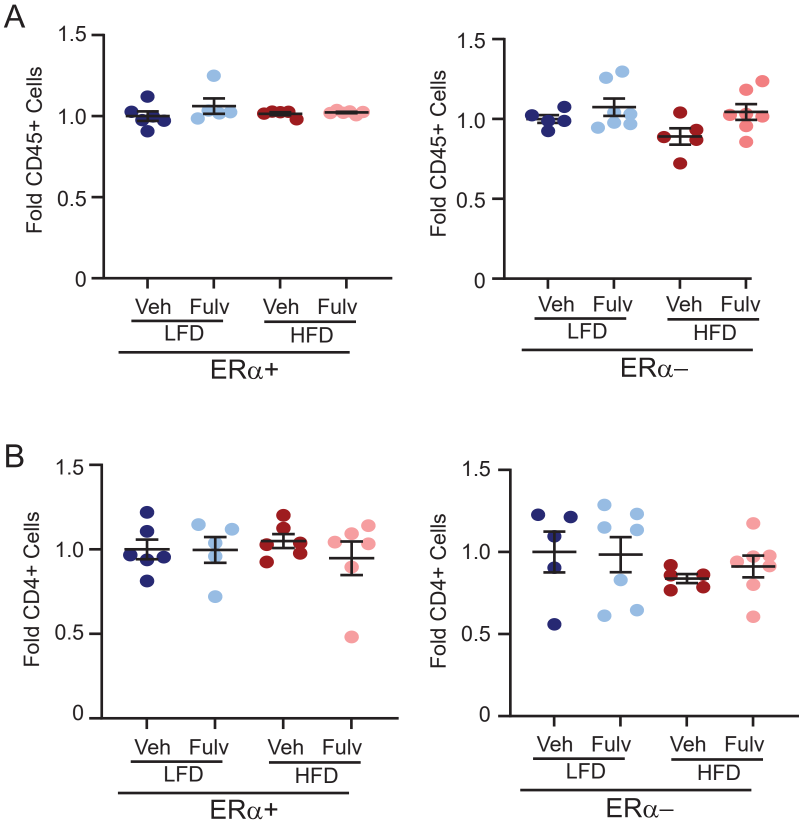



**Figure S2. Immune cell populations in metastatic lungs of mice treated with vehicle or fulvestrant.** Fold change in the percentage of CD45+ cells (A) and CD4+ cells (B) in metastatic lungs of LFD- and HFD-fed mice treated with vehicle or fulvestrant in ERα+ and ERα- tumor models.
