## Supplementary Figure 3 for "Obesity Alters the Immune Response to Estrogen Receptor Blockade and Enhances Sensitivity to PD-1 Immunotherapy in Metastatic Breast Cancer"

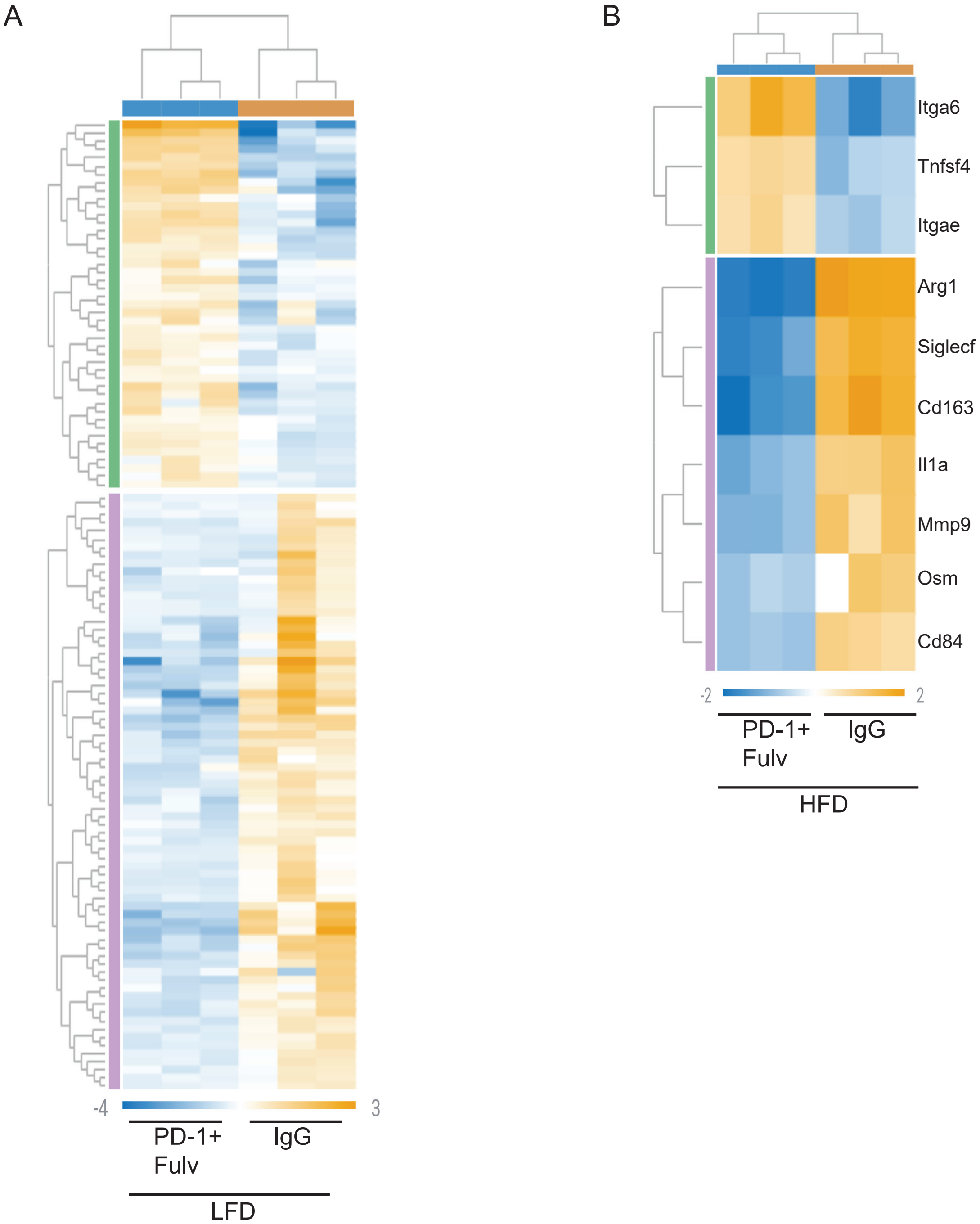


**Figure S3. Differential gene expression in immune cells isolated from metastatic lungs following combined anti-PD-1 and fulvestrant treatment.** (A) Heat map showing significantly differentially expressed genes in immune cells isolated from metastatic lungs of LFD-fed mice bearing ERα+ tumors treated with vehicle plus IgG control or anti-PD-1 antibody plus fulvestrant. (B) Heat map showing significantly differentially expressed genes in immune cells isolated from metastatic lungs of HFD-fed mice bearing ERα+ tumors treated with vehicle plus IgG control or anti-PD-1 antibody plus fulvestrant.
