## Supplementary Figure 4 for "Obesity Alters the Immune Response to Estrogen Receptor Blockade and Enhances Sensitivity to PD-1 Immunotherapy in Metastatic Breast Cancer"

### A ERα+ Cells

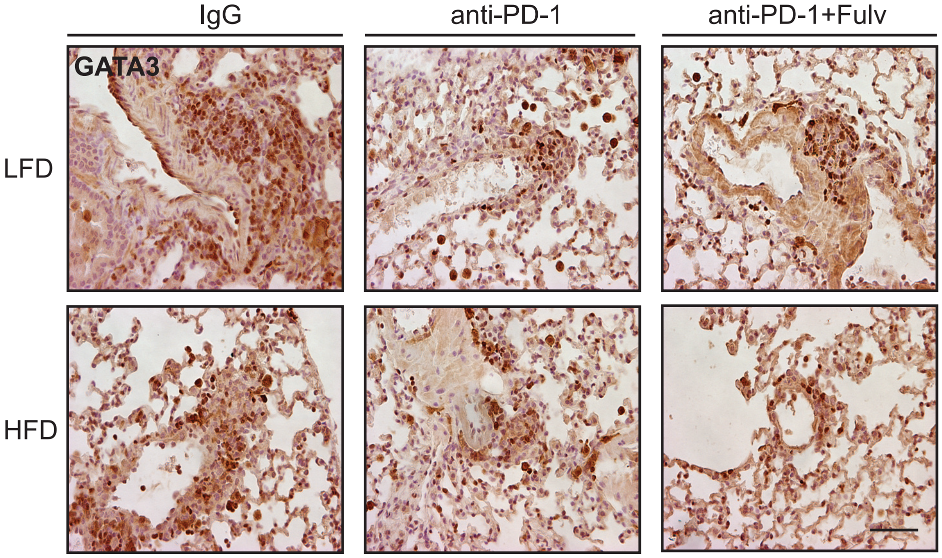


### B ERα– Cells

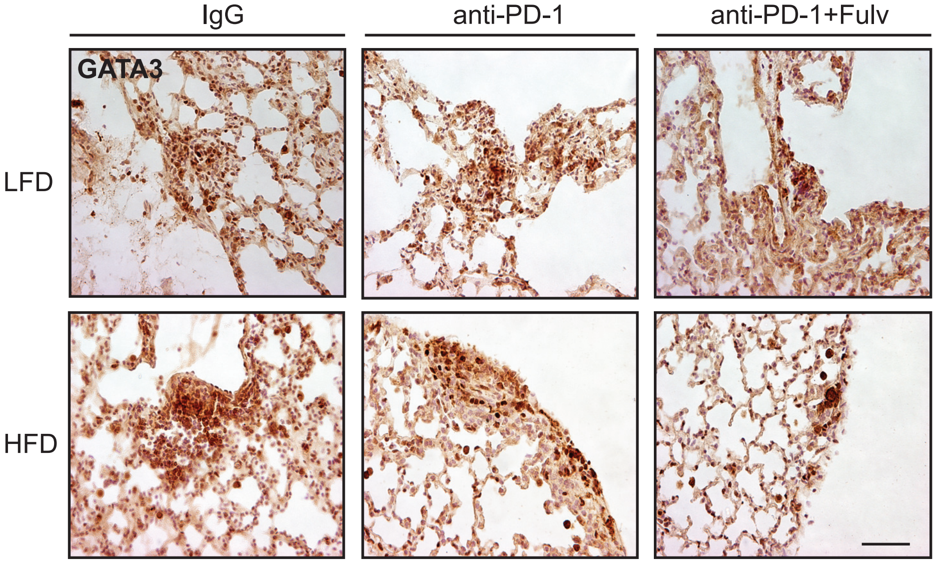


**Figure S4. Representative lung metastases from ERα+ and ERα− tumor-bearing mice.** (A) Representative images of GATA3-positive lung metastatic foci from LFD- and HFD-fed mice bearing ERα+ tumors following treatment with IgG control, anti-PD-1 antibody, or anti-PD-1 antibody plus fulvestrant. (B) Representative images of GATA3-positive lung metastatic foci from LFD- and HFD-fed mice bearing ERα− tumors following treatment with IgG control, anti-PD-1 antibody, or anti-PD-1 antibody plus fulvestrant. Magnification bar= 50 µm.
