## Supplementary Figure 5 for "Obesity Alters the Immune Response to Estrogen Receptor Blockade and Enhances Sensitivity to PD-1 Immunotherapy in Metastatic Breast Cancer"

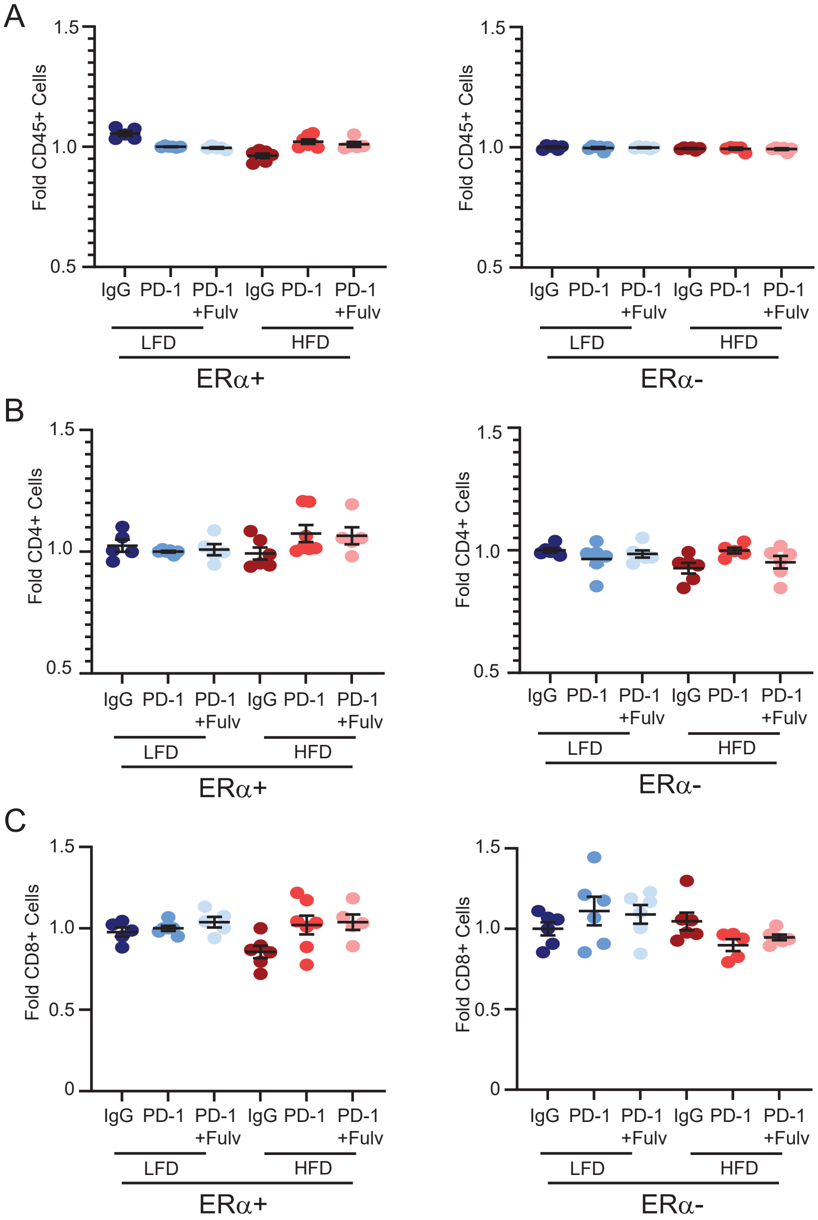


**Figure S5. Immune cell populations in metastatic lungs of mice treated with combination therapy.** Fold change in the percentage of CD45+ cells (A), CD4+ cells (B), and CD8+ cells (C) in metastatic lungs of LFD- and HFD-fed mice treated with IgG, anti-PD-1 antibodies or anti-PD-1 antibodies and fulvestrant in ERα+ and ERα- tumor models.
