## Supplementary Table 1 for "Obesity Alters the Immune Response to Estrogen Receptor Blockade and Enhances Sensitivity to PD-1 Immunotherapy in Metastatic Breast Cancer"

Table S1. Table of experimental antibodies

| **Antibody** | **Dilution** | **Manufacturer** | **Catalog Number** |
| --- | --- | --- | --- |
| CD16/32 | 1 µg/mL | ThermoFisher | 14-0161-86 |
| CD3 | 1 µg/mL | ThermoFisher | 16-0032-82 |
| CD45 (for RNA extraction) | 5 µg/mL | Biolegend | 103101 |
| CD45-eFluor 450 | 5 µg/mL | ThermoFisher | 48-0453-82 |
| CD3 PE-eFluor610 | 20 µg/mL | ThermoFisher | 61-0031-82 |
| CD4 APC | 2 µg/mL | BioLegend | 100515 |
| CD8α-PE/Cy7 | 4 µg/mL | BioLegend | 100721 |
| CD115-Brilliant Violet 711 | 10 µg/mL | BioLegend | 135515 |
| CD11b-Brilliant Violet 605 | 5 µg/mL | BioLegend | 101237 |
| PD-1-PE | 10 µg/mL | BioLegend | 135205 |
| PD-L1-PerCP-eFluor 710 | 2.5 µg/mL | ThermoFisher | 46-5982-82 |
| Estrogen Receptor Alpha (ERα) | 5µg/mL | Millipore Sigma | 06-935 |
| GATA-3 | 3µg/mL | ThermoFisher | MA5-35328 |
