## Supplementary Table 2 for "Obesity Alters the Immune Response to Estrogen Receptor Blockade and Enhances Sensitivity to PD-1 Immunotherapy in Metastatic Breast Cancer"

**Table S2. Comparison of CD45+ immune cells from tumors from LFD and HFD-fed vehicle treated mice.**

CD45+ Isolated from TC2 Tumors

| Gene Nam | LFD Veh 1 | LFD Veh 2 | LFD Veh 3 | HFD Veh 1 | HFD Veh 2 | HFD Veh 3 |
| --- | --- | --- | --- | --- | --- | --- |
| Mmp9 | -2.08335 | -0.98414 | 0.262777 | 1.112477 | 0.563417 | 1.128827 |
| Csf1 | -1.82581 | -0.0547 | -0.33867 | 0.103197 | 0.602887 | 1.513107 |
| Tcrg-V6 | -0.12732 | -0.34814 | -0.9927 | 2.478492 | -0.5747 | -0.43564 |
| Trdv4 | -0.47865 | -0.43268 | -0.71467 | 2.558582 | -0.25714 | -0.67545 |
| Iglc1 | -0.46334 | -0.36224 | -1.74376 | 0.512422 | 2.681732 | -0.62482 |
| Siglecf | -0.74874 | -0.35143 | -1.58095 | 0.75051 | 1.00697 | 0.92364 |
| Nt5e | -0.27729 | -0.20064 | -0.72205 | 0.461113 | 0.418413 | 0.320443 |
| Ccl22 | 1.385478 | -0.2085 | 0.506078 | -0.2868 | -0.69707 | -0.69918 |
| Ccr7 | 0.684537 | -0.10727 | 0.866337 | -0.65602 | -0.34787 | -0.4397 |
| Il12b | 0.879713 | -0.00664 | 0.415923 | -0.10927 | -0.66204 | -0.5177 |
| H2-Ob | 1.152795 | -0.12377 | 0.494705 | -0.20403 | -0.61337 | -0.70635 |
| Cd69 | 0.022678 | 0.288778 | 0.723648 | -0.42543 | -0.09585 | -0.51382 |
| Cd40lg | 0.148013 | 0.672033 | 0.648963 | -0.34968 | -0.25497 | -0.86437 |
| Ctla4 | -0.00356 | 0.686098 | 0.743758 | -0.41103 | -0.45055 | -0.56471 |
| Grap2 | 1.111785 | 0.898415 | -0.22615 | -0.07106 | -0.84662 | -0.86639 |
| Ptpn22 | 0.57069 | 1.22303 | -0.1598 | -0.10864 | -0.82968 | -0.6956 |
| H2-Q1 | 1.029125 | 0.037445 | 0.277405 | -0.95185 | -0.08221 | -0.30993 |
| Trim36 | 0.826375 | 0.031815 | 0.282925 | -0.94634 | 0.261635 | -0.45642 |
| Il21r | 0.634937 | 0.734537 | -0.06018 | -0.45789 | -0.29689 | -0.5545 |
| Clcf1 | 0.680215 | 0.060845 | 0.223635 | -0.1349 | -0.16572 | -0.66409 |
| Pkmyt1 | 0.580397 | 0.321507 | 0.396837 | -0.63976 | 0.094947 | -0.75392 |
| Plscr1 | 0.855693 | 0.333353 | 0.060553 | -0.48697 | -0.22464 | -0.538 |

CD45+ Isolated from Met-1 Tumors

| Gene Nam | LFD Veh 2 | LFD Veh 1 | LFD Veh 3 | HFD Veh 2 | HFD Veh 1 | HFD Veh 3 |
| --- | --- | --- | --- | --- | --- | --- |
| Nos2 | -0.0913 | -0.64779 | -0.53374 | -0.39669 | 0.717975 | 0.951525 |
| E2f2 | -0.15175 | -0.95244 | -0.02273 | 0.093958 | 0.343138 | 0.689828 |
| Ciita | -0.51821 | -0.39607 | -0.3839 | -0.0485 | 0.708152 | 0.638522 |
| Rgs16 | 0.032335 | -1.35332 | -0.11876 | 0.921905 | 0.395985 | 0.121845 |
| Csf1 | 0.027167 | -0.88283 | -0.53316 | 0.621477 | 0.387737 | 0.379617 |
| Crlf1 | -0.24127 | -0.35945 | -0.66921 | 0.927268 | 0.167458 | 0.175208 |
| Irf2 | -0.34881 | -0.1257 | -0.43383 | 0.857313 | 0.094433 | -0.04342 |
| Fos | -0.78 | 0.176553 | -0.63826 | 0.341863 | 0.338503 | 0.561333 |
| Mapk13 | -0.36534 | -0.32518 | -0.51232 | 0.329273 | 0.520553 | 0.353003 |
| Hsd11b1 | -0.19567 | -0.27823 | -0.53614 | 0.135138 | 0.306168 | 0.568738 |
| Cdc20 | -1.3358 | 0.242018 | -0.74581 | 1.095778 | 0.537598 | 0.206218 |
| Gadd45a | -1.16391 | -0.01905 | -1.00688 | 1.589603 | 0.244833 | 0.355393 |
| Ptgs2 | -0.75886 | -0.48612 | -0.85323 | 1.510713 | 0.288813 | 0.298673 |
| Telo2 | -0.93591 | -0.20609 | -0.60896 | 2.332172 | -0.09422 | -0.487 |
| Nprl3 | -1.03975 | -0.30993 | -0.53222 | 2.09227 | 0.11744 | -0.32781 |

| | | | | | | |
|---|---|---|---|---|---|---|
| Orc2 | -0.41406 | -0.04952 | -0.56245 | 1.597043 | -0.40526 | -0.16577 |
| Fzd7 | -0.60263 | -0.60977 | -0.01264 | 1.481017 | -0.08287 | -0.17309 |
| Camk2d | -0.40728 | -0.53745 | -0.51696 | 1.9585 | -0.32277 | -0.17404 |
| Trim2 | -0.32688 | -1.01209 | -0.77753 | 2.142832 | -0.19568 | 0.169342 |
| Pdgfra | -0.48511 | -0.80776 | -0.74312 | 2.408567 | -0.16127 | -0.21129 |
| Il1r1 | -0.22341 | -1.07855 | -0.36594 | 2.008148 | -0.18241 | -0.15783 |
| Twist1 | -0.10108 | -1.11542 | -0.81047 | 2.451412 | -0.19162 | -0.23283 |
| Creb3l2 | -0.09316 | -0.38981 | -0.60897 | 2.981523 | -1.03283 | -0.85677 |
| Rock1 | -0.0643 | -0.77305 | -0.3506 | 2.8464 | -1.07903 | -0.57942 |
| Map2k2 | -0.45985 | -0.51643 | -0.37763 | 2.484377 | -0.50978 | -0.62067 |
| Rorg | -0.40123 | -0.25637 | -0.2442 | 2.660398 | -0.31442 | -1.44417 |
| Stat4 | 1.441852 | 0.121052 | 1.133222 | -1.46998 | -0.74436 | -0.48179 |
| Gzma | 1.318567 | 0.282857 | 0.831077 | -1.23778 | -0.77519 | -0.41952 |
| Tpsab1 | 1.576882 | -0.62212 | 1.370782 | -1.28231 | -0.54112 | -0.50212 |
| Il1rl1 | 1.202438 | -0.27924 | 0.989618 | -1.07818 | -0.24894 | -0.58569 |
| Tpsb2 | 1.265567 | -0.50215 | 0.933367 | -1.21265 | -0.19717 | -0.28695 |
| Ms4a2 | 1.6961 | -0.23459 | 0.63074 | -1.80253 | -0.38886 | 0.09914 |
| Cpa3 | 1.631977 | -0.56691 | 0.918977 | -1.24058 | -0.47555 | -0.2679 |
| Lef1 | 0.19284 | 0.31859 | 1.66418 | -0.4085 | -1.06139 | -0.70572 |
| S1pr1 | -0.14656 | 0.712555 | 1.295875 | 0.047525 | -0.88983 | -1.01958 |
| Tnfsf4 | 0.858692 | 0.726012 | 0.738182 | -0.93213 | -0.46954 | -0.92122 |
| Cd28 | 0.479992 | 0.787122 | 0.972622 | -0.69316 | -0.78113 | -0.76545 |
| Trbc1/2 | 0.189173 | 0.709903 | 1.192293 | -0.98398 | -0.56175 | -0.54565 |
| Tbx21 | 0.9794 | 0.70922 | 1.30635 | -0.48949 | -1.34883 | -1.15665 |
| Trat1 | 1.213277 | 0.473607 | 1.308897 | -0.68857 | -1.69992 | -0.60728 |
| Grap2 | 0.491883 | 0.103063 | 1.214763 | -1.10946 | -0.13009 | -0.57017 |
| Adora2a | 0.736612 | -0.03106 | 0.847842 | -0.73227 | -0.26969 | -0.55144 |
| Nfatc3 | 0.40569 | 0.13551 | 0.72026 | -0.76363 | -0.34996 | -0.14787 |
| Cul2 | 0.48106 | -0.08868 | 0.47097 | -0.42595 | -0.29698 | -0.14042 |
| Tnfrsf9 | 0.378457 | 0.261207 | 0.474287 | -0.74624 | -0.23417 | -0.13353 |
| Cish | 0.590702 | 0.010182 | 0.663892 | -0.16942 | -0.4438 | -0.65156 |
| B4galt1 | 0.544368 | 0.009298 | 0.473068 | -0.18636 | -0.42708 | -0.41329 |
| Il4 | 0.210282 | 0.747462 | 0.274202 | -0.25861 | -0.53299 | -0.44035 |
| Adora2b | 0.516933 | 0.514953 | 0.514183 | -0.03169 | -0.44357 | -1.07082 |
| Tcrg-C4 | 1.170257 | -0.23742 | 0.452817 | -0.34302 | -0.6174 | -0.42522 |
| Cd86 | 0.737683 | -0.19746 | 0.500473 | -0.19014 | -0.32852 | -0.52205 |
