## Supplementary Table 3 for "Obesity Alters the Immune Response to Estrogen Receptor Blockade and Enhances Sensitivity to PD-1 Immunotherapy in Metastatic Breast Cancer"

**Table S3. Comparison of CD45+ immune cells from tumors from LFD-fed mice treated with vehicle or fulvestrant.**

CD45+ Isolated from TC2 Tumors

| Gene Nam | LFD Veh 1 | LFD Veh 2 | LFD Veh 3 | LFD Fulv 1 | LFD Fulv 2 | LFD Fulv 3 |
|---|---|---|---|---|---|---|
| Lifr | -0.13292 | -0.29281 | -0.45235 | -0.40779 | 0.626025 | 0.659825 |
| Efna1 | -1.59274 | -0.14083 | 0.398173 | -0.23535 | 0.917113 | 0.653623 |
| Dusp9 | -1.18745 | 0.264458 | 0.305958 | -0.09309 | 0.718328 | -0.0082 |
| Fadd | -0.16288 | -0.19639 | -0.53454 | 1.639305 | -0.27646 | -0.46906 |
| Mapk13 | -0.93761 | -0.39996 | -0.53166 | 1.11493 | 0.58305 | 0.17125 |
| Il18 | -0.10623 | -0.33881 | -0.8171 | 0.383798 | 0.618038 | 0.260308 |
| Cd276 | -0.4786 | -0.12355 | -1.53209 | 1.004332 | 0.473642 | 0.656262 |
| Gzmg | -0.35683 | -4.0342 | -2.85777 | 3.366693 | 1.545103 | 2.336993 |
| Gzmf | -0.77754 | -2.39602 | -2.63463 | 2.053795 | 1.049175 | 2.705205 |
| Gzmd | -0.23903 | -3.0539 | -3.70755 | 2.71059 | 1.67199 | 2.6179 |
| Il1f9 | 0.102548 | -0.88092 | -3.57896 | 2.416878 | 1.451938 | 0.488518 |
| Gzme | -0.91135 | -2.2668 | -1.01998 | 2.183015 | 0.861535 | 1.153565 |
| Gzmc | 0.07269 | -2.30113 | -1.22523 | 1.19239 | 1.11298 | 1.1483 |
| Adora2a | 0.012833 | 0.885203 | 1.041223 | -1.8777 | 0.216663 | -0.27823 |
| Smad4 | -0.03408 | 1.03327 | 0.66363 | -1.21274 | 0.28873 | -0.73881 |
| Il21r | 0.160423 | 0.955143 | 0.855543 | -0.98142 | -0.37219 | -0.61751 |
| Il15 | 0.155547 | 0.687627 | 0.561487 | -1.07202 | 0.002427 | -0.33506 |
| Cblb | 0.15832 | 0.86043 | 0.42341 | -0.97195 | 0.20344 | -0.67365 |
| Gng12 | -0.18369 | 1.160697 | 0.193447 | -0.56598 | -0.29661 | -0.30785 |
| H2-M3 | 0.080057 | 0.978607 | 0.204097 | -0.2678 | -0.383 | -0.61195 |
| Fyn | -0.25925 | 0.894808 | 0.439718 | -0.3504 | -0.19167 | -0.5332 |
| Igha | -1.0033 | 1.448607 | 0.650567 | -0.64591 | -0.04094 | -0.40901 |
| Ighm | -0.4095 | 1.645597 | 0.847777 | -0.94405 | -0.49605 | -0.64376 |
| Foxo1 | -0.27029 | 0.897833 | 0.545053 | -1.03843 | -0.00837 | -0.12581 |
| Grb2 | -0.11158 | 0.945807 | 0.331507 | -0.74456 | -0.1658 | -0.25536 |
| Timp1 | -0.01949 | 2.652938 | 0.650118 | -1.30846 | -0.12336 | -1.85174 |
| Cd28 | -0.46371 | 2.13505 | 0.85419 | -0.51293 | -0.53084 | -1.48176 |
| Trbc1/2 | -0.21235 | 1.97373 | 0.69033 | -0.5412 | -1.07818 | -0.83233 |
| Il13 | 0.91003 | 1.68704 | 0.1391 | -0.43302 | -1.20656 | -1.09659 |
| Ctla4 | 1.128225 | 1.070565 | 0.380905 | -0.74249 | -0.53756 | -1.29966 |
| Icos | 0.737407 | 1.535137 | 0.896017 | -1.09784 | -0.77827 | -1.29244 |
| Pdcd1lg2 | 0.8006 | 1.18597 | 0.58969 | -1.14396 | -0.20491 | -1.22739 |
| Ms4a1 | 0.794263 | 0.356363 | 1.888273 | -2.60323 | -0.30638 | -0.1293 |
| Spib | 0.5338 | 0.76332 | 1.13239 | -2.50112 | 0.3103 | -0.23869 |
| H2-Q1 | 0.601343 | 0.361383 | 1.353063 | -2.21119 | 0.185193 | -0.2898 |
| Cd226 | 1.223225 | 0.566405 | 0.878345 | -2.61315 | 0.295885 | -0.35072 |
| Trdc | 0.431248 | 1.845188 | 0.992468 | -3.25575 | 0.321208 | -0.33436 |
| Ccl5 | 0.873232 | 1.792932 | 1.064332 | -3.66177 | -0.09162 | 0.022892 |
| Nkg7 | -0.20337 | 2.149933 | 0.102273 | -1.68967 | -0.40021 | 0.041033 |
| Siglech | -0.0555 | 1.885297 | 0.877687 | -1.56317 | -0.59563 | -0.54867 |
| Cxcr6 | 0.256212 | 1.977732 | 0.455332 | -1.91325 | -0.8388 | 0.062772 |
| Pdcd1 | 0.561023 | 1.754013 | -0.31057 | -1.52905 | -0.05604 | -0.41939 |
| Fasl | 0.659775 | 1.827895 | 0.065725 | -2.15276 | 0.037175 | -0.43782 |
| Trgv1/Trgv | 0.527553 | 1.949723 | 0.448073 | -2.50737 | -0.31744 | -0.10055 |
| Il5 | -0.26875 | 1.835238 | 0.359588 | -2.08128 | 0.315098 | -0.15989 |
| Cd209e | 0.28296 | 1.69082 | 0.57027 | -1.8706 | 0.07832 | -0.75177 |
| Ccr2 | 0.009117 | 0.175217 | 0.836617 | -0.19578 | -0.58238 | -0.24278 |
| Jak2 | 0.13762 | 0.10652 | 0.69309 | -0.35541 | 0.04194 | -0.62376 |
| H2-DMa | 0.304067 | 0.196267 | 0.568267 | -0.10653 | -0.22413 | -0.73793 |
| Ccnt1 | -0.43996 | 0.651293 | 0.806213 | -0.2294 | -0.08783 | -0.70033 |
| Fas | -0.06861 | 0.75228 | 0.65927 | -0.4806 | -0.02427 | -0.83807 |
| Rras | -0.17186 | 0.536212 | 0.595862 | -0.13639 | -0.17875 | -0.64508 |
| Rora | 0.034812 | 1.270912 | 0.685562 | -0.4053 | -0.20659 | -1.3794 |
| Tnfrsf18 | -0.12001 | 0.93803 | 0.59286 | -0.13947 | -0.50661 | -0.7648 |
| Ptpn22 | -0.23094 | 1.151892 | 0.499552 | -0.2175 | -0.29505 | -0.90796 |
| H2-DMb2 | 0.957482 | -1.05103 | 1.445782 | -0.64798 | 0.081702 | -0.78596 |
| Trim29 | 0.91096 | -0.20347 | 1.28374 | -1.77604 | 0.29842 | -0.51361 |
| H2-Ab1 | 0.697183 | 0.100283 | 0.671683 | -1.28302 | 0.089083 | -0.27522 |
| Id2 | 0.560467 | 0.553867 | 0.539867 | -0.54013 | 0.190567 | -1.30463 |
| Il12b | 0.701292 | 0.278732 | 1.165082 | -0.91532 | -0.20344 | -1.02635 |
| Plscr1 | 0.172495 | 0.445295 | 0.967635 | -0.49722 | -0.19046 | -0.89776 |
| Ccr7 | 1.366748 | 0.393138 | 1.184948 | -0.95105 | -0.23917 | -1.75461 |
| Ccl22 | 0.841088 | 0.126508 | 1.720488 | -0.12208 | -0.60312 | -1.96288 |
| Il2ra | 0.887345 | 0.650555 | 0.399225 | -0.32655 | -0.98001 | -0.63058 |
| Psmb9 | 0.530352 | 0.756772 | 0.395312 | -0.47814 | -0.69408 | -0.51022 |
| H2-Aa | 0.804233 | 0.174833 | 0.758533 | -1.10917 | -0.20997 | -0.41847 |
| Cd69 | 0.998845 | 0.563975 | 0.297875 | -0.78815 | -0.31777 | -0.75479 |
| Cd40 | 0.670945 | 0.702085 | 0.219855 | -1.01231 | -0.34832 | -0.23227 |
| Cd3d | 0.375592 | 0.683122 | 0.375382 | -1.0833 | -0.43087 | 0.080072 |
| Psme2/2b | 0.486133 | 0.496733 | 0.178933 | -1.13007 | -0.07357 | 0.041833 |
| Trim35 | 0.662132 | 0.154682 | 0.205582 | -0.56544 | -0.22795 | -0.22901 |
| Aph1a | 0.471703 | 0.512193 | 0.229643 | -0.41883 | -0.49193 | -0.30279 |
| Hadhb | 0.093688 | 0.661958 | 0.242388 | -0.87568 | -0.07888 | -0.04347 |
| Dapp1 | 0.168067 | 0.416697 | 0.530077 | -0.57407 | -0.4065 | -0.13426 |
| Batf | 0.264125 | 0.592215 | 0.195535 | -0.72244 | -0.11747 | -0.21198 |
| Cd3g | 0.59981 | 1.02198 | 0.35562 | -1.68304 | -0.49311 | 0.19874 |
| Sh2d1a | 0.355673 | 1.222623 | 0.469433 | -1.19383 | -0.70433 | -0.14958 |
| Tnfsf10 | 0.258985 | 1.225465 | 0.164505 | -1.01921 | -0.50419 | -0.12557 |
| Cd40lg | 1.065712 | 1.088782 | 0.564762 | -2.06875 | -0.05569 | -0.59482 |
| Trat1 | 0.911015 | 0.555575 | 0.836335 | -1.63849 | -0.21039 | -0.45406 |
| Tnfrsf4 | 1.303217 | 0.192897 | 0.477847 | -1.87187 | -0.08121 | -0.02087 |
| Klrk1 | 0.87936 | 0.8089 | 0.43482 | -1.54322 | -0.40684 | -0.17302 |

CD45+ Isolated from Met-1 Tumors

| Gene Nam | LFD Veh 2 | LFD Veh 3 | LFD Veh 1 | LFD Fulv 1 | LFD Fulv 2 | LFD Fulv 3 |
|---|---|---|---|---|---|---|
| Pias2 | -0.81764 | -0.21691 | -0.12478 | 0.375827 | 0.132687 | 0.650827 |
| Aqp1 | -0.65789 | -0.55723 | -0.337 | 0.555622 | 0.356582 | 0.639912 |
| Ciita | -0.59387 | -0.44882 | -0.50869 | -0.02402 | 0.815905 | 0.759475 |
| Ptpn7 | -0.41285 | -0.18096 | -0.33813 | -0.11873 | 0.622368 | 0.428308 |
| Anapc4 | -0.17304 | -0.52723 | -0.48019 | 0.478418 | 0.493498 | 0.208548 |
| Cd276 | -0.16007 | -0.67037 | -0.32971 | -0.04255 | 0.690735 | 0.511945 |
| Dusp9 | -0.21613 | 0.121575 | -2.52327 | 0.598835 | 0.734205 | 1.284775 |
| E2f2 | -0.12229 | 0.017467 | -0.95995 | 0.799587 | 0.297527 | -0.03233 |
| Il13 | 1.403014 | 1.588704 | 0.861404 | -0.2966 | -2.96858 | -0.58795 |
| Tbx21 | 1.214703 | 1.552403 | 0.907563 | -0.97034 | -1.83496 | -0.86937 |
| Stat4 | 1.359343 | 1.061453 | 0.001573 | -0.09872 | -0.74095 | -1.58271 |
| Socs2 | 0.689722 | 1.150992 | -0.45141 | 0.234592 | -0.8106 | -0.8133 |
| Hgf | 1.110852 | 0.548382 | -0.3528 | 0.042322 | -0.97985 | -0.36891 |
| Nfkb1 | 0.611907 | 0.583887 | -0.26104 | -0.00664 | -0.67676 | -0.25134 |
| Il1rl1 | 1.13498 | 0.9329 | -0.38366 | -0.47387 | -0.76531 | -0.44504 |
| Spag9 | 0.67867 | 0.68598 | -0.27814 | -0.29486 | -0.65956 | -0.13209 |
| Csf2 | 0.90347 | 1.12569 | -0.29676 | -1.39705 | -0.03928 | -0.29607 |
| Cpa3 | 1.487132 | 0.784832 | -0.74869 | -1.00122 | -0.31102 | -0.21104 |
| Cd38 | 0.64521 | 0.69314 | -0.21587 | -0.54682 | -0.14375 | -0.43191 |
| Cd86 | 0.727095 | 0.500625 | -0.24501 | -0.4821 | -0.19655 | -0.30408 |
| Nfatc3 | 0.299098 | 0.624408 | -0.00804 | 0.114058 | -0.28108 | -0.74844 |
| Id2 | 0.516617 | 0.549917 | 0.159817 | 0.054317 | -0.62108 | -0.65958 |
| Tax1bp1 | 0.58825 | 0.51684 | -0.20431 | -0.12011 | -0.30256 | -0.47811 |
| Cish | 0.581015 | 0.664955 | -0.03647 | -0.3883 | -0.42286 | -0.39836 |
| Cflar | 0.679337 | 0.589367 | -0.22341 | -0.25927 | -0.58332 | -0.20269 |
| Cd8a | 1.260498 | -0.86123 | 1.194368 | -0.06204 | -0.66363 | -0.86796 |
| Dapp1 | 0.77043 | 0.2694 | -0.03148 | -0.23953 | -0.37545 | -0.39337 |
| Stat3 | 0.466343 | 0.545663 | -0.07884 | 0.001363 | -0.66496 | -0.26958 |
| B4galt1 | 0.566645 | 0.506145 | -0.00536 | 0.163525 | -0.71355 | -0.51742 |
