## Supplementary Table 4 for "Obesity Alters the Immune Response to Estrogen Receptor Blockade and Enhances Sensitivity to PD-1 Immunotherapy in Metastatic Breast Cancer"

**Table S4. Comparison of CD45+ immune cells from tumors from HFD-fed mice treated with vehicle or fulvestrant.**

CD45+ Isolated from TC2 Tumors

| Gene Nam | HFD Veh [illegible] | HFD Veh 2 | HFD Veh 3 | HFD Fulv [illegible] | HFD Fulv [illegible] | HFD Fulv 3 |
| --- | --- | --- | --- | --- | --- | --- |
| Chek1 | -0.92162 | -0.50498 | -0.27281 | 0.605128 | 0.703848 | 0.390438 |
| E2f2 | 0.037478 | -0.80778 | -0.31169 | 0.488738 | 0.102038 | 0.491218 |
| Gata3 | -0.22407 | -0.34509 | -0.47572 | -0.11236 | 0.395137 | 0.762117 |
| Gzmc | -1.10852 | -0.93625 | -1.40101 | 0.815967 | 0.468207 | 2.161617 |
| Gzmf | -1.42845 | -0.56618 | -0.93492 | 1.286432 | 0.310232 | 1.332882 |
| Gzmg | -2.0238 | -0.90261 | -1.03486 | 1.459212 | 0.794322 | 1.707732 |
| Il16 | -0.5468 | -0.57762 | -0.37424 | 0.070653 | 0.403223 | 1.024773 |
| Itga6 | -0.26824 | -0.8484 | -0.33509 | 0.203357 | 0.543847 | 0.704537 |
| Itgae | -0.4995 | -0.62444 | -0.37615 | -0.06525 | 0.594252 | 0.971082 |
| Klrg1 | -0.73574 | -0.54416 | -0.49625 | -0.33452 | 0.73263 | 1.37804 |
| Mcm5 | -0.00492 | -0.47386 | -0.52144 | 0.205608 | 0.299438 | 0.495178 |
| Mcm7 | -0.4174 | -0.34471 | -0.68665 | 0.467542 | 0.421432 | 0.559782 |
| Pdk4 | -0.38215 | 0.002073 | -0.25119 | 0.867073 | 0.475503 | -0.71132 |
| Rasgrp1 | -0.59593 | -0.36526 | -0.32778 | 0.016537 | 0.394157 | 0.878287 |
| Rbl2 | -0.23758 | -0.30688 | -0.41203 | -0.2977 | 0.380637 | 0.873567 |
| Ttk | -0.64438 | -0.09024 | -0.4955 | 0.652138 | 0.311228 | 0.266758 |
| Uhrf1 | -0.14928 | -0.46768 | -0.79717 | 0.329753 | 0.468723 | 0.615643 |
| Ak4 | 1.337013 | 0.773323 | 0.481173 | -0.04181 | -0.88794 | -1.66177 |
| Arg1 | 1.373633 | 1.180633 | 1.202233 | 0.157633 | -1.17767 | -2.73647 |
| B4galt1 | 0.289828 | 0.556828 | 0.361328 | -0.33347 | -0.36197 | -0.51254 |
| Brwd1 | 0.785518 | 0.279358 | 0.111498 | -0.79816 | -0.25197 | -0.12624 |
| Bst2 | -0.29102 | 0.787235 | 0.957955 | -0.56034 | -0.37791 | -0.51594 |
| Cacnb2 | 0.230652 | 0.479942 | 0.150452 | -0.21201 | -0.23502 | -0.41402 |
| Ccl4 | 0.696365 | 0.578075 | 0.597835 | -0.68733 | -0.9485 | -0.23646 |
| Ccr7 | 0.693615 | 1.001765 | 0.909935 | -1.34615 | -0.61511 | -0.64407 |
| Cd163 | 0.839773 | 1.357433 | 0.987093 | 0.236283 | -1.34682 | -2.07377 |
| Cd22 | 0.78672 | 0.77935 | 0.87111 | -0.62179 | -1.41902 | -0.39637 |
| Cd38 | 0.278787 | 1.109367 | 0.675537 | -0.86638 | -0.84376 | -0.35354 |
| Cd40 | 0.8214 | 0.42135 | 0.13964 | -0.57372 | -0.26483 | -0.54384 |
| Cd84 | 0.60519 | 0.49799 | 0.36229 | -0.23461 | -0.59115 | -0.63971 |
| Cd86 | 0.280162 | 0.520902 | 0.188872 | -0.37362 | -0.23092 | -0.3854 |
| Cebpb | -0.32487 | 0.555733 | 0.632233 | -0.09487 | -0.35827 | -0.40997 |
| Cflar | 0.332495 | 0.383015 | 0.250935 | -0.51168 | -0.37963 | -0.07515 |
| Cmklr1 | 0.146143 | 0.460103 | 0.444933 | -0.11018 | -0.48254 | -0.45847 |
| Cxcl1 | 1.347868 | 2.444668 | 2.195068 | -1.29784 | -1.5821 | -3.10766 |
| Cxcl11 | 1.21933 | 0.86658 | 1.02817 | -1.2549 | -1.02758 | -0.8316 |
| Fas | 0.741852 | 0.400692 | 0.103492 | -0.22617 | -0.58688 | -0.43299 |
| Fcer1g | 0.263 | 0.3685 | 0.2628 | -0.0732 | -0.308 | -0.5131 |
| Fcgr2b | 0.47485 | 0.37125 | 0.29815 | -0.09445 | -0.40685 | -0.64295 |
| Fcrlb | 0.67059 | 0.55624 | 0.48243 | -0.1416 | -0.74576 | -0.8219 |
| Gbp2 | 1.065955 | 0.831655 | 0.181955 | -1.07718 | -0.8323 | -0.1701 |
| Gng12 | 0.746463 | 0.393273 | 0.185003 | -0.176 | -0.58956 | -0.55919 |
| H2-D1 | 0.686317 | 0.462517 | 0.464517 | -0.83818 | -0.61118 | -0.16398 |
| H2-K1 | 0.467783 | 0.526883 | 0.467883 | -0.90002 | -0.52992 | -0.03262 |
| H2-M3 | 0.965818 | 0.440078 | 0.040368 | -0.79514 | -0.45431 | -0.19681 |
| Hgf | 0.111848 | 0.783478 | 0.538258 | -0.45067 | -0.52048 | -0.46243 |
| Icam1 | 0.464597 | 0.312307 | 0.241917 | -0.30725 | -0.44088 | -0.27068 |
| Id2 | 0.150167 | 0.668667 | 0.488567 | -0.56083 | -0.34803 | -0.39853 |
| Iglc1 | 0.359083 | 2.528393 | -0.77816 | -1.19907 | -0.33248 | -0.57778 |
| Il10 | 1.120562 | 0.790182 | 1.289342 | -1.83668 | -0.95699 | -0.40642 |
| Il11ra1/2 | 1.005318 | 0.822498 | 0.528598 | -0.48243 | -1.06109 | -0.81289 |
| Il1a | 0.784427 | 0.776937 | 1.057607 | -0.55132 | -1.00215 | -1.06549 |
| Il1rn | 0.46265 | 0.71985 | 0.69925 | -0.45305 | -0.45885 | -0.96985 |
| Il4 | 1.916188 | 1.300398 | 1.106038 | -3.17445 | -0.32015 | -0.82802 |
| Il6 | 0.952643 | 0.391303 | 0.762543 | -0.17666 | -0.60776 | -1.32208 |
| Jag1 | 1.024893 | 0.839563 | 0.709483 | -0.91854 | -0.58714 | -1.06827 |
| Klf2 | -0.14519 | 0.835395 | 0.864915 | -0.60024 | -0.60392 | -0.35098 |
| Lair1 | 0.26589 | 0.75661 | 0.54332 | -0.50049 | -0.66073 | -0.4046 |
| Lamp1 | 0.211183 | 0.462583 | 0.474183 | -0.15342 | -0.48692 | -0.50762 |
| Lefty1 | 0.351078 | 0.716178 | 0.863468 | -0.42525 | -1.49377 | -0.0117 |
| Lepr | -0.41704 | 1.604602 | 1.580162 | -1.92272 | -0.06842 | -0.77659 |
| Map3k8 | 0.384055 | 0.478035 | 0.418425 | -0.32674 | -1.01301 | 0.059225 |
| Mcl1 | 0.0924 | 0.5909 | 0.5221 | -0.4121 | -0.554 | -0.2393 |
| Mif | 0.66814 | 0.12143 | 0.21821 | 0.06457 | -0.46852 | -0.60383 |
| Mmp14 | 0.41288 | 0.54868 | 0.47578 | -0.21771 | -0.45028 | -0.76935 |
| Mmp9 | 0.909375 | 0.360315 | 0.925725 | -0.57933 | -1.01519 | -0.60091 |
| Nfe2l2 | 0.673733 | 0.841833 | 0.484133 | -0.83493 | -0.59286 | -0.57192 |
| Nfil3 | 0.389615 | 0.813915 | 0.720515 | -0.3161 | -0.6866 | -0.92136 |
| Nfkb2 | 0.819487 | 0.217647 | 0.094467 | -0.5541 | -0.44403 | -0.13346 |
| Nfkbia | 0.457155 | 0.704025 | 0.473885 | -0.78508 | -0.51338 | -0.33662 |
| Nos2 | 1.818915 | 0.948945 | 0.395115 | -0.21728 | -1.3556 | -1.59011 |
| Nt5e | 0.429103 | 0.386403 | 0.288433 | -0.10042 | -0.37974 | -0.62379 |
| Oas1a | 0.208698 | 0.361588 | 0.731978 | -0.52439 | -0.57494 | -0.20293 |
| Orc4 | 0.603147 | 0.479597 | -0.17677 | -0.38949 | -0.30127 | -0.2152 |
| Pdcd1lg2 | 0.50145 | 0.80813 | 0.8722 | -0.89599 | -0.62127 | -0.66452 |
| Pmepa1 | 0.21637 | 0.46935 | 0.55848 | -0.47301 | -0.61461 | -0.15658 |
| Psmb10 | 0.70257 | 0.28586 | 0.29162 | -0.55673 | -0.45499 | -0.26833 |
| Psmb9 | 0.935043 | 0.588953 | 0.245713 | -0.91086 | -0.70815 | -0.15071 |
| Ptpn18 | 0.516618 | 0.452848 | 0.033238 | -0.28147 | -0.48196 | -0.23927 |
| Rnf213 | 0.146092 | 0.397302 | 0.649322 | -0.77873 | -0.41308 | -0.00091 |
| Siglec1 | 0.8988 | 0.89382 | 0.78465 | -0.81199 | -1.24874 | -0.51654 |
| Siglecf | 0.573682 | 0.830142 | 0.746812 | -1.00085 | -0.86149 | -0.2883 |
| Siglech | 0.675772 | 1.285412 | 0.660022 | -1.13863 | -0.38413 | -1.09845 |
| Slamf6 | 1.072343 | 0.519103 | 0.278903 | -0.75984 | -0.88976 | -0.22076 |
| Socs2 | 0.136525 | 0.662735 | 0.677205 | -0.69417 | -0.33795 | -0.44436 |
| Spib | 0.117835 | 0.671975 | 0.851675 | -0.36993 | -0.43179 | -0.83978 |
| Timp1 | 1.894465 | 0.757825 | 0.873605 | -0.51748 | -1.3099 | -1.69853 |
| Tlr7 | 0.397018 | 0.760478 | 0.375978 | -0.23512 | -0.55659 | -0.74176 |
| Tnfaip3 | 0.78241 | 0.80421 | 0.40661 | -1.06372 | -0.43537 | -0.49414 |
| Tnfrsf9 | 0.85455 | 0.61435 | 0.52145 | -1.16255 | -0.32295 | -0.50485 |
| Trem2 | 0.752898 | 0.724968 | 0.597608 | 0.049608 | -0.93366 | -1.19142 |
| Tyrobp | 0.484833 | 0.387933 | 0.171333 | -0.20467 | -0.40287 | -0.43657 |
| Vegfa | 0.483208 | 1.414708 | 1.150508 | -0.80899 | -0.81422 | -1.42521 |
| Wnt11 | 1.322475 | 1.514055 | 1.153875 | -1.59824 | -1.70741 | -0.68477 |

CD45+ Isolated from Met-1 Tumors

| Gene Nam | HFD Fulv [illegible] | HFD Fulv [illegible] | HFD Veh 1 | HFD Veh 2 |
| --- | --- | --- | --- | --- |
| Zfp36l2 | 0.362658 | 1.013738 | -1.45601 | 0.079618 |
| H2-T23 | 0.305135 | 0.824055 | -0.85052 | -0.27868 |
| Jund | 0.027875 | 0.725135 | -0.56912 | -0.1839 |
| Stc1 | 1.039708 | 0.319838 | -1.03888 | -0.32066 |
| Efna1 | 0.999848 | -0.09085 | -0.52985 | -0.37914 |
| E2f5 | 0.637447 | 0.112868 | -0.40936 | -0.34095 |
| Fos | 0.420668 | 0.364768 | -0.35105 | -0.43438 |
| Itpr2 | -0.29438 | -0.26088 | -0.19459 | 0.74985 |
| Stat5a/b | -0.55219 | -0.03327 | -0.16317 | 0.748622 |
| E2f1 | -0.34202 | -0.21903 | 0.140115 | 0.420925 |
| Calm1 | -0.45148 | -0.22388 | 0.211525 | 0.463825 |
| Ptgr1 | -0.80559 | -0.05401 | 0.234535 | 0.625055 |
| Plcg2 | -0.55173 | -0.12027 | 0.03933 | 0.63267 |
| Irak4 | -0.28438 | -0.35042 | 0.682318 | -0.04751 |
| Psma1 | -0.32551 | -0.54356 | 0.83869 | 0.03038 |
| Gk | -0.41445 | -0.27662 | 0.551873 | 0.139193 |
| Il18 | -0.39485 | -0.37843 | 0.526855 | 0.246415 |
| Bst2 | -0.42743 | -0.44767 | 0.644812 | 0.230282 |
| Prdm1 | -0.52041 | -0.06861 | 0.35472 | 0.2343 |
| Cdc42 | -0.54158 | -0.12738 | 0.402825 | 0.266125 |
| Jak2 | -0.66737 | -0.30249 | 0.587785 | 0.382065 |
| Lag3 | -0.79398 | -0.13755 | 0.766155 | 0.165365 |
| Nfe2l2 | -0.67207 | -0.11193 | 0.523598 | 0.260407 |
| Irf2 | -1.08745 | -0.28073 | 0.345983 | 1.022193 |
| Prkcb | -1.41063 | 0.143925 | 0.344525 | 0.922175 |
| Cd80 | -1.15362 | -0.00243 | 0.434712 | 0.721332 |
| Tlr2 | -1.02625 | -0.20857 | 0.919555 | 0.315255 |
| Tnfrsf1b | -1.34598 | -0.09009 | 1.000868 | 0.435207 |
| Jarid2 | -1.28707 | 0.02034 | 0.88762 | 0.37911 |
| Icosl | -1.18518 | 0.04744 | 0.80509 | 0.33265 |
| Ceacam1 | -0.97603 | -0.13519 | 0.56498 | 0.54624 |
| Oas1a | -1.09487 | -0.07506 | 0.663085 | 0.506835 |
| Ncf4 | -0.9789 | 0.091035 | 0.611435 | 0.276425 |
| Slamf6 | -1.06852 | 0.035363 | 0.957923 | 0.075233 |
| Il10rb | -0.9311 | 0.039513 | 0.775433 | 0.116153 |
| H2-Ob | -1.30491 | 0.329487 | 0.651148 | 0.324278 |
| Il10ra | -1.33638 | 0.18254 | 0.83727 | 0.31657 |
| Tnf | -1.38767 | 0.283255 | 1.007275 | 0.097135 |
| Lcp2 | -1.32328 | 0.182457 | 0.972427 | 0.168398 |
| Il1rn | -2.35113 | -0.13177 | 1.355788 | 1.127117 |
| Cd19 | -1.84818 | -0.32926 | 1.03387 | 1.14357 |
| Ighv3 | -2.58703 | -0.21397 | 1.306648 | 1.494358 |
| Trac | -1.70692 | -0.60304 | 1.532075 | 0.777875 |
| Ccr5 | -2.13083 | -0.30222 | 1.581172 | 0.851873 |
| Tnfrsf4 | -2.13332 | -1.61441 | 2.35878 | 1.38895 |
| Cxcl2 | -2.36164 | -0.35462 | 1.778005 | 0.938245 |
| Xcl1 | -2.61917 | 0.221668 | 2.872928 | -0.47542 |
| Ccl3 | -2.35905 | 0.050638 | 2.163817 | 0.144597 |
| Il1r2 | -2.22181 | -0.23681 | 2.156273 | 0.302342 |
| H2-DMb2 | -2.39611 | -0.39176 | 2.19222 | 0.59565 |
| Ms4a1 | -2.47492 | -0.37104 | 2.329131 | 0.516831 |
| Ms4a4a | -2.07869 | -0.13497 | 1.58257 | 0.63109 |
| H2-Aa | -1.8881 | 0.032 | 1.3954 | 0.4607 |
| Il1f9 | -2.17815 | 0.340772 | 1.691192 | 0.146183 |
| Gzmc | -2.27477 | 0.359627 | 1.705128 | 0.210017 |
| Cd40 | -2.13849 | 0.145973 | 1.383173 | 0.609343 |
| Ccr1 | -2.29894 | 0.286065 | 1.365855 | 0.647015 |
| Cd79b | -2.44894 | -0.05555 | 1.809678 | 0.694818 |
| Cd8b1 | -2.43244 | 0.086483 | 1.786643 | 0.559313 |
| Cxcl11 | -1.40794 | -0.03341 | 1.56179 | -0.12044 |
| Slc2a3 | -1.16883 | -0.11939 | 1.63522 | -0.347 |
| Ifng | -1.23356 | -0.2996 | 1.722493 | -0.18934 |
| Lair1 | -1.23628 | 0.282637 | 1.175447 | -0.2218 |
| Ifit3/3b | -1.26105 | 0.02341 | 1.35493 | -0.11729 |
| Cxcr6 | -0.99444 | -0.11295 | 1.386918 | -0.27952 |
| Il2ra | -1.18857 | -0.13913 | 1.404923 | -0.07723 |
| Rasgrp1 | -1.149 | -0.09956 | 1.22209 | 0.02647 |
| Sell | -1.2246 | -0.03191 | 1.379162 | -0.12266 |
| Ccl4 | -1.83355 | -0.12198 | 1.774585 | 0.180935 |
| Klrk1 | -1.88531 | 0.012128 | 1.766737 | 0.106447 |
| Klrd1 | -1.44716 | -0.34328 | 1.508888 | 0.281557 |
| Ccl5 | -1.34179 | -0.2823 | 1.581105 | 0.042975 |
| Fcgr1 | -1.63635 | -0.11743 | 1.393915 | 0.359855 |
| Pira1 | -1.7444 | 0.01964 | 1.54423 | 0.18053 |
| H2-DMb1 | -1.70624 | -0.12842 | 1.6222 | 0.21246 |
| Cd3g | -1.48644 | -0.48209 | 1.955052 | 0.013472 |
| Fpr1 | -1.55035 | -0.35335 | 1.78422 | 0.11948 |
| Siglecf | -1.6678 | -0.41192 | 2.188723 | -0.10901 |
| Fcgr4 | -1.71963 | -0.2711 | 2.151545 | -0.16083 |
| Cd33 | -1.44965 | 0.029743 | 0.814233 | 0.605672 |
| Icos | -1.24241 | -0.13853 | 0.821708 | 0.559238 |
| Cd14 | -1.43417 | -0.03844 | 0.863858 | 0.608757 |
| Cd200r1 | -1.61444 | 0.283005 | 1.019695 | 0.311735 |
| Entpd1 | -1.62542 | 0.15129 | 1.03973 | 0.4344 |
| Il9r | -1.73804 | 0.365843 | 0.703443 | 0.668753 |
| Aldh1b1 | -1.55092 | 0.289922 | 0.668162 | 0.592832 |
| Fcer1g | -1.42836 | 0.178382 | 0.867102 | 0.382872 |
| Lyn | -1.27674 | 0.136567 | 0.669088 | 0.471088 |
| Cd68 | -1.45151 | 0.183817 | 0.772597 | 0.495097 |
| Lck | -1.60858 | 0.04785 | 1.02555 | 0.53518 |
| Ptafr | -1.58021 | -0.0613 | 1.056597 | 0.584918 |
| Ctla4 | -1.5171 | -0.26122 | 1.175918 | 0.602408 |
| Batf | -1.72401 | -0.12709 | 1.27935 | 0.57175 |
| Cdh1 | -1.60241 | -0.12656 | 1.257145 | 0.471815 |
| 4632428N | -1.49867 | 0.064188 | 1.195538 | 0.238948 |
| Itgal | -1.449 | -0.14767 | 1.282738 | 0.313938 |
| H2-Ab1 | -1.39703 | -0.01153 | 1.194175 | 0.214375 |
