## Supplementary Table 5 for "Obesity Alters the Immune Response to Estrogen Receptor Blockade and Enhances Sensitivity to PD-1 Immunotherapy in Metastatic Breast Cancer"

**Table S5. Comparison of CD45+ immune cells from tumors from LFD or HFD-fed mice treated with fulvestrant**

CD45+ Isolated from TC2 Tumors

| Gene Nam | HFD Fulv 1 | HFD Fulv 2 | HFD Fulv 3 | LFD Fulv 1 | LFD Fulv 2 | LFD Fulv 3 |
|---|---|---|---|---|---|---|
| Cd5 | 0.87007 | 1.43022 | -0.11231 | -0.362 | 0.48493 | -2.31093 |
| Trdc | 1.1191 | 2.11236 | 0.25897 | 0.24736 | -0.40821 | -3.3296 |
| Trgv1/Trgv[illegible] | 0.71778 | 1.9675 | -0.57358 | -0.04622 | 0.17067 | -2.23615 |
| Xcl1 | 0.39101 | 1.98965 | -0.45928 | -0.14631 | 0.07795 | -1.85303 |
| Cd3e | 1.02952 | 1.51683 | -0.53939 | -0.44943 | 0.38139 | -1.93892 |
| Tnfrsf4 | 0.96816 | 1.40457 | -0.42347 | -0.07298 | -0.01264 | -1.86364 |
| Trac | 1.03087 | 1.42236 | -0.6295 | -0.38632 | 0.21861 | -1.65603 |
| Cd3g | 0.84901 | 1.41945 | -0.58056 | -0.39661 | 0.29524 | -1.58654 |
| Ighm | 1.90155 | 0.34109 | -0.19642 | -0.4835 | -0.63121 | -0.9315 |
| Trat1 | 0.93841 | 0.96105 | -0.31979 | 0.0307 | -0.21297 | -1.3974 |
| Plcg1 | 0.49081 | 0.98909 | -0.28257 | -0.08219 | -0.03252 | -1.08264 |
| Cd209e | 1.037 | -0.30757 | 1.03676 | 0.33761 | -0.49248 | -1.61131 |
| Chek1 | 0.56304 | 0.24963 | 0.46432 | -0.38683 | -0.01382 | -0.87632 |
| Siglech | 1.02372 | 0.3094 | 0.26922 | -0.22726 | -0.1803 | -1.1948 |
| Slc2a3 | 0.49792 | 0.66369 | 0.06142 | 0.02683 | 0.09545 | -1.34531 |
| Foxo1 | 0.35997 | 0.79082 | -0.1295 | 0.04207 | -0.07537 | -0.98799 |
| Cdh1 | 0.83015 | 0.1827 | 0.88215 | -0.3528 | -1.56956 | 0.02738 |
| Ccr2 | 0.31343 | 0.38953 | 0.25103 | -0.56007 | -0.22047 | -0.17347 |
| Rasgrp1 | 0.26589 | 0.75002 | -0.11173 | -0.30168 | -0.04578 | -0.55671 |
| Il27ra | 0.07592 | 1.03297 | 0.07406 | 0.16402 | -0.43651 | -0.91044 |
| Gata3 | 0.37619 | 0.74317 | -0.13131 | 0.1404 | -0.33459 | -0.79387 |
| Tcf7 | 0.36797 | 1.67847 | -0.88544 | -0.29601 | -0.29101 | -0.574 |
| Sh2d1a | 0.59685 | 1.55999 | -0.86444 | -0.45255 | 0.1022 | -0.94205 |
| Cd3d | 0.59683 | 1.19839 | -0.56792 | -0.36193 | 0.14901 | -1.01436 |
| Il2ra | 0.58648 | 1.25436 | -0.44571 | -0.79935 | -0.44992 | -0.14589 |
| Itgae | 0.42746 | 0.80429 | -0.23204 | -0.54039 | -0.32817 | -0.13117 |
| Cpa3 | 2.68939 | 1.67959 | -2.67595 | -1.35514 | -0.37291 | 0.03499 |
| Tpsab1 | 2.78433 | 1.85523 | -2.48637 | -1.89454 | -0.56347 | 0.30483 |
| Il1rl1 | 1.83089 | 1.1712 | -1.51133 | -0.60167 | -1.07666 | 0.18756 |
| Ms4a2 | 2.76957 | 1.92173 | -2.39872 | -1.6649 | -0.72485 | 0.09716 |
| Tpsb2 | 2.7146 | 1.7053 | -2.40418 | -1.55355 | -0.73032 | 0.26816 |
| Tyk2 | -0.78736 | 0.05345 | -0.72972 | -0.43543 | -1.14605 | 3.04512 |
| Zfp36l2 | -0.82866 | -0.24022 | -0.51145 | 0.21548 | -0.49926 | 1.86412 |
| Lif | -0.64512 | -0.34564 | -0.1071 | 0.60363 | -0.36613 | 0.86038 |
| Fcrlb | -0.54516 | -0.6213 | 0.059 | 0.43918 | -0.18189 | 0.85015 |
| Map2k2 | -0.71806 | -0.31539 | -0.10175 | 0.14239 | -0.39921 | 1.39203 |
| Junb | -0.47733 | -0.58533 | -0.33313 | 0.38797 | -0.42333 | 1.43117 |
| Vegfa | -0.5443 | -1.15529 | -0.53907 | 1.00663 | -0.22341 | 1.45543 |
| Ptgs2 | -0.65748 | -0.53364 | -0.57688 | 0.80285 | -0.0633 | 1.02845 |
| Jag1 | -0.15947 | -0.6406 | -0.49087 | 1.33176 | -0.81701 | 0.77618 |
| Adora2b | -0.08767 | -0.65578 | -0.49308 | 1.23615 | -0.86103 | 0.86143 |
| Nfkbia | -0.41639 | -0.23963 | -0.68809 | 0.91631 | -0.33233 | 0.76011 |
| Cd80 | -0.3157 | -0.35325 | -0.47651 | 0.82904 | -0.67277 | 0.98921 |
| Cd274 | -0.46013 | -0.15233 | -0.25845 | 0.81687 | -0.69311 | 0.74713 |
| Cxcl2 | -0.62911 | -0.73556 | -0.21109 | 1.76701 | 0.25341 | -0.44465 |
| Lpar1 | -0.47221 | 0.0549 | -1.14545 | 1.43636 | 0.34944 | -0.22305 |
| Il10 | -0.51217 | 0.0384 | -1.39186 | 2.29496 | 0.19627 | -0.62558 |
| Cxcl1 | -1.02728 | -2.55284 | -0.74302 | 3.90469 | -0.04419 | 0.46262 |
| Il6 | -0.38704 | -1.10136 | 0.04406 | 2.19291 | -0.86704 | 0.11846 |
| Il1a | -0.63416 | -0.6975 | -0.18333 | 1.43065 | -0.22567 | 0.31002 |
| Gzmf | -1.48499 | -0.46234 | -0.50879 | -0.06817 | 1.58786 | 0.93645 |
| Gzme | -1.14405 | -0.10705 | -0.48234 | 0.03997 | 0.332 | 1.36145 |
| Tnfrsf1a | -0.56402 | -0.3801 | -0.32293 | -0.13747 | 0.09529 | 1.30922 |
| Dtx4 | -0.51109 | -0.43869 | -0.69049 | 0.11045 | -0.12354 | 1.65337 |
| Slc8a1 | -0.48469 | -0.31775 | -0.54692 | -0.18841 | 0.20611 | 1.33167 |
| Tyrobp | -0.42988 | -0.46358 | -0.23168 | -0.01168 | -0.07738 | 1.21422 |
| Icam1 | -0.36958 | -0.19938 | -0.23595 | 0.06248 | -0.12599 | 0.86844 |
| Rheb | -0.2681 | -0.41777 | -0.27745 | 0.19523 | -0.25735 | 1.02543 |
| Nfe2l2 | -0.37041 | -0.34947 | -0.61248 | 0.79308 | 0.18388 | 0.35538 |
| Nfil3 | -0.47881 | -0.71357 | -0.10831 | 0.7387 | -0.03443 | 0.5964 |
| Cebpb | -0.4843 | -0.536 | -0.2209 | 0.6816 | 0.1052 | 0.4544 |
| Lefty1 | -1.42088 | 0.06119 | -0.35236 | 0.74403 | 0.46835 | 0.49965 |
| Map3k8 | -0.9594 | 0.11283 | -0.27313 | 0.63727 | 0.03009 | 0.45232 |
| H2-D1 | -0.4052 | 0.042 | -0.6322 | 0.4444 | -0.0242 | 0.5752 |
| Csf1r | -0.3107 | -0.3557 | -0.2925 | 0.0173 | 0.4653 | 0.4763 |
| Cacnb2 | -0.29811 | -0.47711 | -0.2751 | 0.38277 | -0.01628 | 0.68382 |
| Il11ra1/2 | -0.60906 | -0.36086 | -0.0304 | 0.49285 | -0.06704 | 0.57451 |

CD45+ Isolated from Met-1 Tumors

| Gene Nam | LFD Fulv 1 | LFD Fulv 2 | LFD Fulv 3 | HFD Fulv 2 | HFD Fulv 1 |
|---|---|---|---|---|---|
| Ppm1f | -1.23917 | -0.27373 | -0.1382 | 0.92828 | 0.72284 |
| Stc1 | -0.93565 | -0.55235 | 0.13495 | 1.03645 | 0.31658 |
| Ghr | -1.37775 | -0.39438 | 0.06426 | 1.47724 | 0.23062 |
| Mmp3 | -1.6346 | -0.49923 | 0.20334 | 1.31284 | 0.61763 |
| Eya4 | -0.32692 | -2.19155 | 0.18909 | 1.46298 | 0.86642 |
| Trpc1 | -0.33376 | -2.52032 | 0.44528 | 1.13421 | 1.27461 |
| Nt5e | -0.4475 | -0.90113 | 0.05637 | 0.94277 | 0.34948 |
| Tnfrsf10b | -0.49838 | -0.9845 | -0.21684 | 1.38809 | 0.31163 |
| Ltbp1 | -0.71698 | -1.14104 | -0.09344 | 1.41895 | 0.5325 |
| Ptprk | -1.60473 | -0.98393 | 0.17431 | 1.48472 | 0.92964 |
| Osmr | -1.69197 | -0.81963 | 0.29797 | 1.51296 | 0.70067 |
| Fzd2 | -1.0653 | -0.92993 | -0.37936 | 1.83151 | 0.54308 |
| Elovl4 | -1.59279 | -1.45742 | -0.26942 | 2.49667 | 0.82294 |
| Itga10 | -1.61944 | -0.60959 | -0.44046 | 1.31132 | 1.35817 |
| Fabp4 | -1.38562 | -0.99499 | -0.08234 | 1.55054 | 0.91241 |
| Zfp36l2 | -0.78977 | -0.91006 | 0.0258 | 0.51147 | 1.16255 |
| H2-T23 | -0.86026 | -0.2355 | 0.17448 | 0.20118 | 0.7201 |
| Rras | -0.34645 | -0.55396 | 0.05408 | 0.45196 | 0.39438 |
| Gsk3b | -0.56803 | -0.54369 | 0.08386 | 0.59943 | 0.42842 |
| Jund | -0.35359 | -0.42467 | -0.25904 | 0.17001 | 0.86727 |
| Pycr2 | -0.32632 | -0.15778 | -0.2593 | 0.24376 | 0.49964 |
| Atm | -0.16886 | -0.35542 | -0.21989 | 0.45665 | 0.28751 |
| Pkn2 | -0.35425 | -0.34816 | -0.04866 | 0.56012 | 0.19093 |
| Shc4 | -0.90025 | -0.02791 | -1.38424 | 1.60425 | 0.70813 |
| Efna1 | -0.63649 | -0.0073 | -0.87721 | 1.30586 | 0.21516 |
| Yes1 | -0.33698 | -0.46464 | -0.9909 | 1.10611 | 0.68643 |
| Cdc20 | -0.22094 | -0.57099 | -0.84932 | 1.06116 | 0.58008 |
| Lif | -0.55111 | -0.41574 | -0.64278 | 1.09294 | 0.5167 |
| Timp1 | -0.61482 | -0.40819 | -0.38022 | 0.96527 | 0.43797 |
| Akt3 | 0.04316 | -0.3069 | -0.54775 | 0.87985 | -0.06836 |
| Gata3 | -0.39064 | -0.62723 | -0.2466 | 1.04674 | 0.21774 |
| Gnas | -0.56773 | -0.61817 | -0.30867 | 1.03673 | 0.45786 |
| Fos | -0.61733 | -0.00404 | -0.37237 | 0.52482 | 0.46892 |
| Cacnb2 | -0.36826 | -0.23288 | -0.61124 | 0.43169 | 0.78069 |
| Jun | -0.34909 | -0.19361 | -0.54911 | 0.68358 | 0.40825 |
| Ms4a1 | 3.30226 | -0.18685 | 0.41618 | -2.81773 | -0.71385 |
| Cd79b | 2.18941 | 0.65641 | -0.01542 | -2.6119 | -0.21851 |
| Cd19 | 2.07429 | -0.3753 | 0.26837 | -1.74314 | -0.22422 |
| Cd3e | 1.84979 | -0.13822 | 0.29304 | -1.99149 | -0.01314 |
| Card11 | 2.12832 | -0.35522 | 0.12495 | -2.20849 | 0.31043 |
| Il1rn | 1.65008 | 0.55561 | 0.77785 | -2.60144 | -0.38208 |
| Ccr5 | 1.23846 | 1.01769 | 0.57464 | -2.3297 | -0.50109 |
| H2-Aa | 0.94226 | 0.93516 | 0.65256 | -2.22504 | -0.30494 |
| Lck | 1.63517 | 0.77055 | 0.26366 | -2.1629 | -0.50647 |
| Ctla4 | 1.74232 | 0.89518 | -0.01176 | -1.94081 | -0.68493 |
| Ms4a4a | 1.739 | 1.2302 | 0.26521 | -2.58906 | -0.64534 |
| Gzmc | 1.75748 | 0.53378 | -0.02419 | -2.45074 | 0.18366 |
| Il16 | 1.27635 | 0.98109 | -0.35448 | -2.00343 | 0.10045 |
| Cd3d | 1.475 | 0.77748 | -0.14144 | -1.94651 | -0.16455 |

| | | | | | |
|---|---|---|---|---|---|
| Cd8b1 | 2.15066 | 1.23873 | -0.48017 | -2.71408 | -0.19516 |
| Cd209e | 2.05699 | 0.87043 | -0.44937 | -2.29096 | -0.18708 |
| Cd200r1 | 1.01147 | 1.0425 | 0.05541 | -2.00342 | -0.10598 |
| Ccl4 | 1.37783 | 1.12088 | 0.02508 | -2.11768 | -0.40611 |
| Batf | 1.17521 | 0.90723 | 0.16656 | -1.92296 | -0.32604 |
| Il1r2 | 1.4567 | 1.21245 | -0.30449 | -2.17483 | -0.18983 |
| Cd96 | 1.67429 | 1.48774 | -0.39466 | -2.14314 | -0.62422 |
| Siglecf | 1.2485 | 1.4949 | -0.55742 | -1.72094 | -0.46506 |
| Ighg | 2.50861 | 1.52501 | -0.02809 | -3.71832 | -0.28719 |
| Ighv3 | 1.50249 | 2.20228 | 0.07003 | -3.07393 | -0.70087 |
| Xcl1 | 1.87679 | 1.89352 | -0.04777 | -3.28169 | -0.44084 |
| Tnfrsf4 | 3.01756 | 0.92027 | 0.43841 | -2.44758 | -1.92866 |
| H2-DMb2 | 2.26138 | 1.23586 | 0.42616 | -2.96387 | -0.95952 |
| Cd3g | 1.76565 | 1.55144 | -0.06792 | -2.12675 | -1.1224 |
| Trac | 1.85219 | 1.07683 | 0.02306 | -2.02798 | -0.9241 |
| Gbp2b | -2.6088 | 1.61404 | 1.60765 | -0.93438 | 0.3215 |
| Stat1 | -0.18055 | 0.46209 | 0.87096 | -0.93747 | -0.21501 |
| Itgax | 0.04542 | 0.3942 | 0.7103 | -1.21876 | 0.06884 |
| Ptpn7 | -0.06623 | 0.67487 | 0.48081 | -1.10802 | 0.01859 |
| Inpp5d | 0.20573 | 0.51342 | 0.29951 | -1.07046 | 0.0518 |
| Cdc14b | 0.24715 | 0.96749 | 0.1782 | -1.24835 | -0.14447 |
| Tlr1 | 0.09431 | 1.02877 | 0.32401 | -1.46009 | 0.01302 |
| Irf8 | 0.46128 | 0.73658 | 0.39233 | -1.3968 | -0.19338 |
| Lair1 | 0.38422 | 0.74908 | 0.50168 | -1.57695 | -0.05803 |
| Ptpn6 | 0.43045 | 0.66158 | 0.5267 | -1.50867 | -0.11004 |
| Lag3 | 0.30236 | 0.48665 | 0.84303 | -1.14424 | -0.48781 |
| Oas1a | 0.38667 | 0.71977 | 0.40085 | -1.26356 | -0.24375 |
| Pirb | 0.35231 | 0.63208 | 0.43346 | -1.45252 | 0.03469 |
| Lyn | 0.42789 | 0.59803 | 0.4224 | -1.43081 | -0.0175 |
| Cd80 | 0.82838 | 0.13188 | 0.36051 | -1.23597 | -0.08478 |
| Slamf6 | 0.64407 | 0.10137 | 0.68364 | -1.26647 | -0.16259 |
| Tlr2 | 0.84909 | 0.1527 | 0.45877 | -1.13912 | -0.32144 |
| Ccl2 | 0.65145 | 0.67135 | 0.14132 | -1.33465 | -0.12949 |
| Icosl | 0.55652 | 0.44109 | 0.2993 | -1.26476 | -0.03214 |
| Cd84 | 0.42442 | 0.55176 | 0.37042 | -1.36326 | 0.01668 |
| Fcrlb | 0.0339 | 0.58431 | 0.31858 | -0.82418 | -0.11261 |
| Psme2/2b | 0.06786 | 0.59682 | 0.28144 | -0.64871 | -0.29739 |
| Vav3 | 0.29095 | 0.48644 | 0.20657 | -0.65062 | -0.33334 |
| Rbl2 | 0.28231 | 0.41769 | 0.17178 | -0.69535 | -0.17643 |
| Hadhb | 0.32032 | 0.51982 | 0.08288 | -0.68508 | -0.23795 |
| Tgfb1 | 0.34367 | 0.32429 | 0.27142 | -0.87649 | -0.06287 |
| Casp8 | 0.44459 | 0.45711 | -0.14632 | -0.85184 | 0.09647 |
| Irf2 | 0.54216 | 0.28849 | 0.12856 | -0.88296 | -0.07624 |
| Prdm1 | 0.74139 | 0.0586 | 0.29983 | -0.77581 | -0.32401 |
| Nfe2l2 | 0.506 | 0.34703 | 0.1141 | -0.76363 | -0.20349 |
| Calm1 | 0.45224 | 0.23504 | 0.04744 | -0.48116 | -0.25356 |
| Lamp1 | 0.34472 | 0.26416 | 0.13843 | -0.57664 | -0.17067 |
| Cdc42 | 0.37676 | 0.41486 | 0.04606 | -0.62594 | -0.21174 |
| Ptgr1 | 0.4221 | 0.64648 | 0.07561 | -0.94788 | -0.1963 |
| Alox5 | 0.51155 | 0.56253 | 0.13799 | -1.15798 | -0.0541 |
| Il10rb | 0.66131 | 0.55673 | 0.0433 | -1.11597 | -0.14536 |
| Ncf4 | 0.2891 | 0.59183 | 0.15898 | -1.05493 | 0.015 |
| Ptpn18 | 0.39167 | 0.69263 | 0.17396 | -1.37077 | 0.11252 |
| Ptprc | 0.32776 | 0.56914 | 0.17995 | -1.1449 | 0.06805 |
| Cd40 | 0.78369 | 1.47755 | 0.62686 | -2.58629 | -0.30183 |
| Klrk1 | 0.45227 | 1.21325 | 0.96828 | -2.26563 | -0.36819 |
| Fcgr4 | 0.74561 | 0.9741 | 1.10962 | -2.13894 | -0.69041 |
| Cxcl11 | 0.19025 | 0.93677 | 1.17 | -1.83578 | -0.46125 |
| Fcgr1 | 0.57812 | 1.0154 | 0.64791 | -1.88018 | -0.36126 |
| H2-DMb1 | 0.9071 | 1.04247 | 0.57479 | -2.05108 | -0.47326 |
| Fpr1 | 0.87616 | 0.96423 | 0.29595 | -1.66666 | -0.46966 |
| Ccl5 | 0.80669 | 0.94206 | 0.41219 | -1.61021 | -0.55072 |
| Klrd1 | 0.93028 | 1.58022 | -0.03914 | -1.78762 | -0.68374 |
| Il2ra | 1.02565 | 1.139 | 0.30462 | -1.75936 | -0.70992 |
| Ccr1 | 1.03032 | 0.98436 | 0.30807 | -2.45387 | 0.13113 |
| Aldh1b1 | 0.86577 | 1.00114 | 0.38178 | -2.04477 | -0.20393 |
| Pira1 | 0.99173 | 1.074 | 0.41811 | -2.12393 | -0.35989 |
| Ifit3/3b | 0.462 | 1.19253 | 0.42342 | -1.68121 | -0.39675 |
| Cd33 | 0.39085 | 0.96823 | 0.40776 | -1.62312 | -0.14373 |
| Ccr2 | 0.63004 | 1.17888 | 0.41777 | -1.98303 | -0.24367 |
| Itgal | 0.87843 | 0.74397 | 0.67155 | -1.79765 | -0.49632 |
| Mmp9 | 1.02475 | 0.45714 | 0.8004 | -1.7587 | -0.52358 |
| 4632428N | 0.75868 | 0.86196 | 0.33446 | -1.75897 | -0.19611 |
| H2-Ab1 | 0.60786 | 0.81076 | 0.60316 | -1.70364 | -0.31814 |
| Sp100 | 0.70897 | 0.62616 | 0.29898 | -1.64215 | 0.00802 |
| Il9r | 0.48933 | 0.6247 | 0.26837 | -1.74314 | 0.36074 |
| H2-Ob | 0.85787 | 0.51325 | 0.21582 | -1.61067 | 0.02373 |
| Il10ra | 0.74315 | 0.58608 | 0.17046 | -1.50931 | 0.00961 |
| Cd4 | 0.80396 | 0.64715 | 0.41308 | -2.01347 | 0.1493 |
| Entpd1 | 0.74517 | 0.59974 | 0.56136 | -1.84148 | -0.06477 |
| Tlr7 | 0.54993 | 0.65289 | 0.78354 | -2.04511 | 0.05877 |
| H2-DMa | 0.31717 | 0.74338 | 0.74754 | -1.91322 | 0.10514 |
| Lcp2 | 0.5036 | 0.78151 | 0.50503 | -1.64795 | -0.14221 |
| Prkcb | 0.59155 | 0.5733 | 0.53348 | -1.62643 | -0.07188 |
| Fcer1g | 0.45372 | 0.67392 | 0.64392 | -1.68914 | -0.0824 |
| Cdh1 | 1.5175 | 0.43584 | 0.1496 | -1.7894 | -0.31355 |
| Ptpn22 | 1.39692 | 0.18437 | 0.31935 | -1.73602 | -0.16463 |
| Ccl22 | 1.21123 | 0.24974 | 0.36734 | -1.9661 | 0.13778 |
| Ikzf1 | 0.97674 | 0.45261 | 0.2807 | -1.73082 | 0.02076 |
| Cd68 | 0.78443 | 0.38395 | 0.44343 | -1.62358 | 0.01175 |
| Ptafr | 0.92576 | 0.33815 | 0.42056 | -1.60168 | -0.08277 |
| Cd14 | 0.89723 | 0.25783 | 0.42563 | -1.4882 | -0.09247 |
| Jak2 | 1.01686 | 0.40198 | -0.23416 | -0.77478 | -0.4099 |
| Tigit | 1.02746 | 0.67251 | -0.29478 | -1.06528 | -0.33991 |
| Sesn1 | 1.02707 | 0.50483 | -0.35739 | -1.04698 | -0.12752 |
| St3gal6 | 0.89043 | 0.59517 | -0.64087 | -0.38935 | -0.45539 |
| Pias1 | 0.69996 | 0.33284 | -0.34793 | -0.49069 | -0.19416 |
| Lamtor3 | 0.46102 | 0.2932 | -0.07091 | -0.16775 | -0.51557 |
| Irak4 | 0.28406 | 0.24541 | 0.19862 | -0.33103 | -0.39707 |
| Bst2 | 0.41202 | 0.36784 | 0.26826 | -0.51395 | -0.53419 |
| Psma1 | 0.58698 | 0.66196 | -0.05159 | -0.48964 | -0.70769 |
| Bid | 0.18105 | 0.7678 | -0.1103 | -0.53685 | -0.30172 |
| Il18 | 0.2929 | 0.59003 | -0.07373 | -0.41282 | -0.3964 |
| Klrg1 | 1.09975 | 0.97209 | -0.38424 | -1.39575 | -0.29187 |
| Sell | 1.1034 | 0.71451 | -0.18092 | -1.41483 | -0.22214 |
| Cxcr6 | 0.82783 | 1.00503 | 0.01127 | -1.36282 | -0.48133 |
| Ceacam1 | 1.2053 | 0.90771 | -0.03358 | -1.46013 | -0.61929 |
| Rasgrp1 | 1.14879 | 0.75908 | -0.00839 | -1.47447 | -0.42503 |
| Tslp | 1.58071 | 1.25665 | -0.77775 | -0.78926 | -1.27034 |
| Ctsw | 1.66777 | 0.88561 | -0.73375 | -1.00831 | -0.81131 |
| Sh2d1a | 1.87225 | 0.8821 | -1.61174 | -0.62325 | -0.51937 |
| Iglc1 | 1.61087 | 1.1792 | -1.19505 | -1.29968 | -0.29533 |
| Ifng | 1.33622 | 1.23713 | -0.88474 | -1.31129 | -0.37733 |
| Cd101 | 1.17363 | 1.05746 | -0.63229 | -1.05885 | -0.53993 |
| Cd69 | 1.36511 | 0.35847 | -0.41844 | -1.086 | -0.21916 |
| Siglech | 1.24579 | 0.6176 | -0.42803 | -1.26962 | -0.16574 |
| Cd5 | 1.68367 | 0.51419 | -0.28575 | -1.61919 | -0.29292 |
| Icos | 1.47791 | 0.65636 | 0.01992 | -1.62903 | -0.52515 |
| Irf4 | 1.07423 | 0.62464 | 0.15728 | -1.5912 | -0.26493 |
| Tnfrsf1b | 1.31484 | 0.60221 | 0.01847 | -1.59571 | -0.33982 |
| Gzmd | 1.43513 | 0.17818 | 0.01825 | -1.28277 | -0.34881 |
| Jarid2 | 1.04671 | 0.27795 | 0.24355 | -1.43782 | -0.13041 |
