## Supplementary Table 6 for "Obesity Alters the Immune Response to Estrogen Receptor Blockade and Enhances Sensitivity to PD-1 Immunotherapy in Metastatic Breast Cancer"

**Table S6. Comparison of CD45+ immune cells from TC2 tumors from LFD or HFD-fed mice treated with IgG or anti-PD-1+fulvestrant.**

LFD fed mice treated with IgG or anti-PD-1+fulvestrant

| Gene Nam | 3 LFD Fulv_PD1 | 1 LFD Fulv_PD1 | 2 LFD Fulv_PD1 | 3 LFD Veh | 1 LFD Veh | 2 LFD Veh |
|---|---|---|---|---|---|---|
| Ltbp1 | 2.642625 | 2.059295 | 2.117105 | -3.042665 | -1.25805 | -2.51832 |
| Twist1 | 1.804138333 | 1.629868333 | 1.305098333 | -3.1718617 | -0.55716 | -1.01008 |
| Efna1 | 1.198246667 | 1.037836667 | 1.066566667 | -2.2213633 | -0.79931 | -0.28197 |
| Ptprk | 1.124915 | 1.206485 | 0.989375 | -1.699085 | -1.08439 | -0.53731 |
| Aqp1 | 1.160845 | 0.802495 | 1.045345 | -0.871745 | -1.03466 | -1.10229 |
| Mapk13 | 0.716638333 | 0.882438333 | 0.874528333 | -1.1119417 | -0.60415 | -0.75751 |
| Itga6 | 1.184166667 | 0.976566667 | 1.362566667 | -1.5603633 | -0.62373 | -1.3392 |
| Fcgr4 | 1.108683333 | 1.162683333 | 1.240783333 | -0.0961967 | -0.90411 | -2.51185 |
| Fpr1 | 0.864815 | 1.252545 | 0.956955 | 0.331025 | -1.46931 | -1.93604 |
| Fabp4 | 0.778816667 | 0.654386667 | 0.136546667 | -0.3376033 | 0.014067 | -1.24621 |
| Cd276 | 0.553573333 | 0.829693333 | 0.803213333 | -0.4688867 | -0.1437 | -1.5739 |
| Klf2 | 0.783003333 | 1.145073333 | 0.850813333 | -0.4190867 | -0.68509 | -1.67472 |
| Csf1 | 0.86918 | 0.96978 | 1.00784 | -0.52075 | -0.26664 | -2.05941 |
| Bcl2l1 | 0.892816667 | 0.654686667 | 0.620716667 | -0.3766833 | -0.75478 | -1.03675 |
| Atp2a2 | 0.85927 | 0.48127 | 0.66797 | -0.20125 | -1.03142 | -0.77584 |
| 4632428N | 0.423951667 | 0.439851667 | 0.567851667 | 0.2558517 | -0.84859 | -0.83892 |
| Cebpb | 0.44755 | 0.61225 | 0.42295 | 0.02025 | -0.65135 | -0.85165 |
| Csf3 | 0.492275 | 0.959895 | -0.070275 | -1.299305 | -0.22518 | 0.142585 |
| Hdac7 | 0.140493333 | 0.502163333 | 0.323133333 | -0.7359767 | -0.12128 | -0.10854 |
| Pbx1 | 0.129615 | 0.843455 | 0.842075 | -1.261425 | -0.23169 | -0.32204 |
| Kdm3a | 0.182821667 | 0.507031667 | 0.399061667 | -0.5669383 | -0.34005 | -0.18193 |
| Atp7a | 0.196091667 | 0.224001667 | 0.436011667 | -0.4232883 | -0.14037 | -0.29245 |
| Ifit1 | 0.437156667 | 0.518726667 | 0.749076667 | -1.4393133 | 0.497317 | -0.76296 |
| Hdc | 0.753135 | 0.905285 | 0.401775 | -1.152295 | 0.289575 | -1.19748 |
| Rsad2 | 0.269363333 | 1.044833333 | 0.078783333 | -0.9278567 | 0.523343 | -0.98847 |
| Cul2 | 0.474611667 | 0.136491667 | 0.240471667 | -0.3054183 | -0.49019 | -0.05597 |
| Maml3 | 0.464815 | 0.334875 | 0.549965 | -0.478775 | -0.78607 | -0.08482 |
| Jarid2 | 0.49054 | 0.36715 | 0.22158 | -0.13521 | -0.85754 | -0.08652 |
| Ptprs | 0.781635 | 0.380855 | 0.105835 | -0.720435 | -0.31433 | -0.23357 |
| Nt5e | 0.641211667 | 0.251801667 | 0.363321667 | -0.7137083 | -0.22216 | -0.32047 |
| Ppp2r5b | 0.32161 | 0.43036 | -0.03205 | -0.28618 | -0.06142 | -0.37232 |
| Pik3ca | 0.291783333 | 0.344913333 | 0.320143333 | -0.4113867 | -0.32721 | -0.21825 |
| Sfrp1 | 1.095288333 | 0.498778333 | 0.943258333 | -1.5587917 | -0.35913 | -0.6194 |
| Smad3 | 0.851118333 | 0.276638333 | 0.998648333 | -1.1814817 | -0.49638 | -0.44854 |
| Lefty1 | 0.822426667 | -0.392983333 | 0.917536667 | -0.6140633 | -0.32128 | -0.41163 |
| Itgav | 0.997525 | 0.221195 | 0.504205 | -0.780035 | -0.46254 | -0.48036 |
| Ticam1 | 0.28597 | 0.20096 | 0.31009 | -0.01581 | -0.17872 | -0.60249 |
| Il10ra | 0.377731667 | 0.396681667 | 0.236121667 | -0.0317083 | -0.43987 | -0.53896 |
| Lyn | 0.55127 | 0.45717 | 0.44717 | 0.00746 | -0.83697 | -0.6261 |
| Dgka | 0.609351667 | 0.567291667 | 0.346731667 | -0.2068283 | -0.71412 | -0.60243 |
| Entpd1 | 0.496016667 | 0.364816667 | 0.372516667 | -0.1197733 | -0.59542 | -0.51815 |
| Hdac9 | -0.242406667 | 0.777753333 | 0.332543333 | 0.1035133 | -0.54482 | -0.42659 |
| Tnfrsf1b | 0.25017 | 0.76569 | 0.23118 | -0.16497 | -0.5314 | -0.55067 |
| Cd79b | -0.115016667 | 0.805263333 | 0.549573333 | -0.4695367 | -0.26988 | -0.50041 |
| Lifr | 0.230908333 | 0.501138333 | 0.532178333 | -0.2345117 | -0.42425 | -0.60546 |
| Ptprc | -0.38905 | -0.25295 | -0.24595 | -0.34655 | 0.78755 | 0.44695 |
| Gng12 | -0.196426667 | -0.388756667 | -0.185546667 | -0.2897967 | 1.024713 | 0.035813 |
| Grb2 | -0.299231667 | -0.154511667 | -0.339661667 | -0.2086017 | 0.819008 | 0.182998 |
| Ptpn7 | -0.583093333 | -0.510803333 | -0.625833333 | -0.2464533 | 0.929757 | 1.036427 |
| Tnfaip3 | -0.339216667 | -0.499416667 | -0.432216667 | -0.3449167 | 1.046383 | 0.569383 |
| Pkn2 | -0.26566 | -0.32904 | -0.50515 | -0.58094 | 1.11925 | 0.56154 |
| Gnas | -0.165525 | -0.317755 | -0.416025 | -0.541505 | 0.918825 | 0.521985 |
| Cd28 | -0.575945 | -0.445905 | -0.476075 | -0.779115 | 1.789785 | 0.487255 |
| Atf4 | -0.428483333 | -0.461723333 | -0.623683333 | -0.2897833 | 1.300337 | 0.503337 |
| Slamf6 | -1.103743333 | -0.223813333 | -0.029983333 | -0.5000233 | 1.462597 | 0.394967 |
| Cd84 | -0.697993333 | -0.413963333 | -0.449553333 | -0.0542233 | 1.197867 | 0.417867 |
| Dnm1l | -0.526438333 | -0.425738333 | -0.483168333 | -0.2596883 | 1.216812 | 0.478222 |
| Rora | -0.219973333 | -0.538633333 | -0.499413333 | -0.1824833 | 1.023757 | 0.416747 |
| Cdyl | -0.283468333 | -0.306238333 | -0.467068333 | -0.2345283 | 0.912672 | 0.378632 |
| Smc3 | -0.275835 | -0.305945 | -0.414855 | -0.383775 | 0.854235 | 0.526175 |
| Timp1 | -0.329711667 | -0.852681667 | -1.075501667 | -0.3342817 | 2.308368 | 0.283808 |
| Cebpd | -0.356781667 | -0.315851667 | -1.214781667 | -0.2738917 | 1.965298 | 0.196008 |
| Cd163 | -0.891613333 | -0.237573333 | -1.437673333 | 0.2401767 | 2.381577 | -0.05489 |
| Trbc1/2 | -0.849588333 | -0.651568333 | -1.148398333 | -0.1192783 | 2.036952 | 0.731882 |

| | | | | | | |
|---|---|---|---|---|---|---|
| Il7r | -0.500323333 | -0.539773333 | -0.836923333 | -0.3685233 | 1.494107 | 0.751437 |
| Il5 | -2.618294 | -0.6298412 | -1.3063712 | 0.6345188 | 2.708649 | 1.211339 |
| Arg1 | -1.146566667 | -0.890266667 | -0.905366667 | 0.1456333 | 2.234733 | 0.561833 |
| Trdc | -0.858485 | -0.995565 | -0.846125 | 0.268795 | 1.652885 | 0.778495 |
| Cd209e | -1.159553333 | -1.060913333 | -0.485053333 | 0.3639067 | 1.741917 | 0.599697 |
| Ncr1 | -0.796816667 | -2.480786667 | -1.048796667 | 1.1758833 | 2.179633 | 0.970883 |
| Tbx21 | -0.037105 | -1.508085 | -2.184615 | 0.756275 | 1.692905 | 1.280625 |
| Gzma | -0.448875 | -1.045385 | -1.329595 | 0.678405 | 1.928195 | 0.217255 |
| Trdv4 | -1.035593333 | -1.439453333 | -0.946063333 | 0.9948267 | 1.246957 | 1.179327 |
| Cdh1 | -0.839673333 | -0.962243333 | -0.712773333 | 0.5408967 | 0.830107 | 1.143687 |
| Cd40lg | -0.428726667 | -1.305336667 | -0.882336667 | 1.0585533 | 1.051763 | 0.506083 |
| Ehhadh | -0.416226667 | -0.905816667 | -0.634826667 | 0.6386433 | 0.657733 | 0.660493 |
| Cd226 | -0.399141667 | -0.650511667 | -0.837241667 | 0.9899883 | 0.303318 | 0.593588 |
| Il1b | -0.3562 | -0.7013 | -0.4181 | 1.0763 | -0.0138 | 0.4131 |
| Pctp | -0.881658333 | -0.865188333 | 0.150151667 | 0.6987317 | 0.522882 | 0.375082 |
| Ptger4 | -0.823146667 | -0.759136667 | -0.336136667 | 0.3499433 | 0.888913 | 0.679563 |
| Pdcd1lg2 | -0.654768333 | -0.673098333 | -0.506178333 | 0.5803217 | 0.935822 | 0.317902 |
| Psmb9 | -0.576703333 | -0.244973333 | -0.637823333 | 0.4831767 | 0.679717 | 0.296607 |
| Il15 | -0.786491667 | -0.145951667 | -1.112001667 | 0.3959283 | 0.898158 | 0.750358 |
| Mysm1 | -0.309633333 | -0.164873333 | -0.893883333 | 0.0994767 | 0.739717 | 0.529197 |
| Tnfrsf9 | -0.294983333 | -0.532503333 | -0.871663333 | 0.3589167 | 0.564017 | 0.776217 |
| Nfkbib | -0.064303333 | -0.276463333 | -0.707523333 | 0.2816167 | 0.389867 | 0.376807 |
| Dapp1 | -0.373013333 | -0.496773333 | -0.631413333 | 0.3239767 | 0.542757 | 0.634467 |
| Cd40 | -0.171573333 | -0.601723333 | -0.493523333 | 0.5893867 | 0.590667 | 0.086767 |
| Fcrlb | -0.457756667 | -0.451156667 | -0.405226667 | 0.2986233 | 0.921893 | 0.093623 |
| Cd48 | -0.25038 | -0.38809 | -0.40992 | 0.21443 | 0.86766 | -0.0337 |
| Tnfsf10 | -0.369085 | -0.504005 | -0.595575 | 0.226015 | 1.162645 | 0.080005 |
| Il11ra1/2 | -0.493823333 | -0.524733333 | -0.433433333 | 0.0537367 | 1.156107 | 0.242147 |
| Mx1 | -0.526163333 | -0.518593333 | -0.610163333 | 0.0827967 | 1.397937 | 0.174187 |
| Junb | -0.441416667 | -0.418416667 | -0.510616667 | 0.0857833 | 1.267283 | 0.017383 |
| Fcgr2b | -0.6319 | -0.3209 | -0.4589 | 0.1214 | 0.972 | 0.3183 |
| Lpl | -0.87796 | -0.94653 | -0.86302 | 0.61155 | 0.10761 | 1.96835 |
| Trim29 | -1.74069 | -0.75224 | -0.84381 | 1.38659 | 0.2423 | 1.70785 |
| Ccl22 | -1.110783333 | -1.328783333 | -1.105843333 | 1.1539867 | 0.409537 | 1.981887 |
| Klrb1a | -1.416673333 | -1.128663333 | -1.483263333 | 1.3580867 | 0.165437 | 2.505077 |
| Fabp1 | -1.383253333 | -0.564723333 | -1.071333333 | 0.2845967 | 1.221227 | 1.513487 |
| H2-Eb1 | -0.93179 | -0.61369 | -1.06281 | -0.12192 | 1.39967 | 1.33054 |
| Cd200r1 | -1.095443333 | -0.891723333 | -0.522563333 | 0.1573667 | 0.954837 | 1.397527 |
| Socs2 | -0.700503333 | -0.644323333 | -0.669173333 | 0.1733467 | 0.575327 | 1.265327 |
| H2-DMb2 | -0.290911667 | -0.576401667 | -0.181451667 | 0.8834183 | -1.15487 | 1.320218 |
| H2-Q1 | -0.310255 | -0.839645 | -0.931215 | 0.550245 | 0.280425 | 1.250445 |
| Crlf1 | -0.063341667 | -0.789131667 | -0.632771667 | 0.2825783 | -0.10272 | 1.305388 |
| Ptgs2 | -0.56806 | -0.73451 | -0.57204 | 0.22683 | 0.62584 | 1.02194 |
| Trim36 | -0.63937 | -0.8733 | -0.32745 | 0.54305 | 0.26209 | 1.03498 |
| Ccr2 | -0.796533333 | -0.903933333 | -0.382033333 | 0.3900667 | 0.526367 | 1.166067 |
| Icam1 | -0.436621667 | -0.402361667 | -0.686581667 | 0.2466583 | 0.724618 | 0.554288 |
| Nfe2l2 | -0.335116667 | -0.609616667 | -0.447416667 | 0.1899833 | 0.717783 | 0.484383 |
| Il1rl2 | -0.589626667 | -0.346596667 | -0.466736667 | 0.2453333 | 0.319463 | 0.838163 |
| Itgax | -0.628911667 | -0.399061667 | -0.425051667 | 0.1804883 | 0.437428 | 0.835108 |
| Rras | -0.341056667 | -0.341626667 | -0.523396667 | -0.0627767 | 0.615433 | 0.653423 |
| Il21r | -0.36382 | -0.31556 | -0.55345 | -0.05854 | 0.70632 | 0.58505 |
| Orc4 | -0.117438333 | -0.620838333 | -0.305228333 | -0.0856283 | 0.583282 | 0.545852 |
| Fas | -0.42688 | -0.2098 | -0.352 | -0.15957 | 0.63146 | 0.51679 |
| Cul1 | -0.405853333 | -0.362763333 | -0.297463333 | -0.0504733 | 0.521167 | 0.595387 |
| HFD fed mice treated with IgG or anti-PD-1+fulvestrant | | | | | | |
| Gene Nam | 2 HFD Fulv_PD1 | 1 HFD Fulv_PD1 | 3 HFD Fulv_PD1 | 3 HFD Veh | 1 HFD Veh | 2 HFD Veh |
| Itga6 | 0.987205 | 1.648995 | 1.358455 | -1.121475 | -1.69088 | -1.18231 |
| Tnfsf4 | 0.670526667 | 0.788056667 | 0.698516667 | -0.9831633 | -0.60729 | -0.56664 |
| Itgae | 0.618443333 | 0.847513333 | 0.538583333 | -0.6732367 | -0.78743 | -0.54388 |
| Arg1 | -1.750883333 | -1.840583333 | -1.750383333 | 1.8965167 | 1.714217 | 1.731117 |
| Siglecf | -1.69069 | -1.55326 | -1.13312 | 1.31024 | 1.57745 | 1.48938 |
| Cd163 | -1.88867 | -1.50916 | -1.41262 | 1.37624 | 1.90465 | 1.52956 |
| Il1a | -1.223466667 | -0.973826667 | -0.832796667 | 0.9158833 | 0.919143 | 1.195063 |
| Mmp9 | -1.049913333 | -1.044583333 | -0.831543333 | 1.1473267 | 0.609027 | 1.169687 |
| Osm | -0.83793 | -0.57465 | -0.66758 | 0.00166 | 1.0971 | 0.9814 |
| Cd84 | -0.838543333 | -0.738983333 | -0.816513333 | 0.9091467 | 0.812647 | 0.672247 |
